# Combined eDNA and spectral variability facilitate rapid assessment of plant diversity in Arctic tundra landscapes

**DOI:** 10.64898/2026.11.27.769726

**Authors:** Jakob J. Assmann, Debora S. Obrist, Erin Cox, Gilda Varliero, Beat Frey, Gabriela Schaepman-Strub

## Abstract

Global warming and industrial development are changing the Arctic tundra, but plant diversity baselines are missing for much of the biome. This applies especially to the highest latitudes and non-vascular plants, limiting our ability to assess ecosystem change and protect biodiversity. We developed a scalable protocol integrating eDNA metabarcoding and drone-derived spectral variability maps to assess plant species richness in tundra landscapes. We tested the protocol in three landscapes in Nunavut, Canada. Soil DNA metabarcoding (trnL and ITS2) detected 83% of the landscapes’ vascular plant species observed in the botanical surveys. Bryophyte species outnumbered vascular species, but eDNA detection was poor, likely due to limitations in the generic plant markers and reference database. Spectral variability was strongly correlated with species richness at the plot-scale (r =0.64), enabling spatial prediction of species richness and fine-scale mapping of plant diversity across the landscapes. Our findings demonstrate a high potential for eDNA metabarcoding and spectral variability to accelerate plant diversity surveys in the Arctic tundra. Once fully developed for bryophytes, eDNA-based protocols could rapidly expand our capacity for botanical surveys of all land plants across the tundra biome, for example, during the International Polar Year 2032/33 or within the Circumpolar Biodiversity Monitoring Programme.

## Introduction

Rapid warming [1] and increasing industrial activity [2] are causing unprecedented environmental changes in the Arctic. Yet plant biodiversity data remain sparse for the region and the data gaps are particularly pronounced in the High Arctic [3,4], where some of the most dramatic climate-driven shifts are expected to occur [5,6]. Arctic plants include many uniquely cold-adapted species, whose geographic ranges are constrained by the limits of the polar environment, leaving them with few or no opportunities to track suitable climates as temperatures continue to rise [7,8]. Arctic plants also play key roles in feedback processes within the Earth System, for example through carbon sequestration and storage in tundra soils [9,10] or changes in surface albedo such as those brought on by shrubification [11]. Plants further provide the foundation for terrestrial Arctic food webs, supplying forage, pollen resources and habitat for organisms higher up the food chain [5,12]. Arctic plant diversity thus supports livelihoods and traditional lifestyles in the region but also impacts people and societies worldwide. The lack of comprehensive biodiversity baselines restricts our capacity to detect and monitor ecological change, predict its consequences for ecosystem functioning and identify areas of high conservation value. Improving biodiversity assessments in the Arctic is essential for informing environmental stewardship and conservation efforts in the region.

Arctic fieldwork is logistically challenging (Moraru et al., 2024; Ruck et al., 2022; Strouk & Maisonobe, 2024), and limited taxonomic expertise of bryophytes often results in their omission from botanical surveys. Yet, environmental DNA (eDNA) metabarcoding and drone-based multispectral imagery offer new opportunities for biodiversity surveys in the region [13,14]. eDNA metabarcoding detects organisms from small fragments of DNA in the environment, inferring their taxonomic identity from a short barcode region of the genome [15,16]. For plants, eDNA can be recovered from rapidly collected soil samples, providing point observations of species presence [17,18]. Drones enable rapid collection of high-resolution aerial imagery at landscape-scale that captures fine-scale variation in tundra vegetation missed by medium-resolution satellite observations [13]. Recent advances in drone technologies have lowered barriers to adoption [19,20], enabling use by non-experts. The upcoming International Polar Year 2032/33 (IPY5) provides a unique opportunity to scale up biodiversity surveys using these technologies in a coordinated effort that includes scientists, conservation practitioners and community members, with benefits extending beyond IPY5 to biodiversity observing initiatives such as GBIOS [21] and CAFF’s Circumpolar Biodiversity Monitoring Programme (CBMP). However, to fully utilise this opportunity, we need to determine under which conditions these technologies provide reliable assessments of plant diversity in tundra ecosystems.

Soil DNA metabarcoding has been shown as a suitable method for estimating plant diversity at global scales [17], but Arctic ecosystems bring on their unique challenges and opportunities. The relatively simple and fast collection of the soil sample in the field [17,22] makes the method particularly promising for botanical data collection during Arctic-fieldwork, and the resulting data could be especially valuable for cryptic taxa, such as bryophytes [23]. Bryophytes play important roles in Arctic ecosystems [24] but can be challenging to identify in the field even for experts [25]. Two studies have shown that soil DNA samples can determine vascular plant diversity in Arctic tundra ecosystems. Edwards et al. [26] showed that vascular plant presence at plot-scale is well detected in soil DNA on Svalbard and Parisy et al. [14] demonstrated that soil DNA was able to replicate a vascular plant diversity assessment at landscape-scales in Zackenberg, Greenland. However, it remains unclear whether these insights extrapolate to different regions and how we can best operationalise the method for scaling up biodiversity surveys across the Arctic.

Multispectral or hyperspectral drone imagery provide high enough resolution to capture the fine-scale variability in tundra ecosystems [13,27]. Combined with the spectral variability hypothesis [28], reflectance data could be used to link remotely sensed spectral diversity to on-the-ground plant diversity (e.g., species richness). The spectral variability hypothesis is based on a simple assumption: The more variability in the surface reflectance of a vegetated area the higher its plant diversity [28]. The hypothesis has been shown to work well in some ecosystems and at some scales [29,30], but empirical tests in Arctic ecosystems remain scarce, especially using high-resolution drone data [30,31]. If the hypothesis is applicable in tundra systems, drone-derived spectral variability maps could provide easily scalable means for providing the landscape context for point samples of plant diversity.

Here we assess the suitability of soil DNA metabarcoding and drone-derived spectral variability for the mapping of Arctic plant diversity. Specifically, we ask: 1) Can eDNA observations of vascular plants and bryophytes supplement botanical surveys to estimate plant species richness at landscape-scales? 2) How well does drone-derived spectral variability predict plant biodiversity at the plot-scales? To answer these questions, we developed and tested a preliminary protocol for sampling vascular plant and bryophyte richness at the landscape scale with future scalability in mind. Our study therefore allows us to gain valuable insights on the combined use of these two methods that will assist with the development of refined sampling protocols for future efforts, for example, during the International Polar Year 2032/33.

We tested the protocol across three landscapes on Victoria Island, Nunavut, Canada (Figure 1a) on the border between the Low and High Arctic. To facilitate streamlining and optimisation, we carried out the test with a high sampling effort and two sampling designs. We surveyed a total of 16 plots in each landscape, half of them arranged in a regular grid and half in a stratified random sampling design (Figure 1b). For each plot, we conducted conventional botanical surveys based on morphology (hereafter “botanical surveys”) and collected soil samples for eDNA metabarcoding (Figure 1c). For the latter, we assigned the molecular taxonomy based on a specifically curated reference database for Amplicon Sequence Variants (ASVs) for the ITS2 and trnL markers (primers ITS-S24 [32] and ITS4 [33], and trnL-g and trnL-h [34]). Lastly, we collected multispectral drone imagery for each study site with an average resolution of 8-9 cm.

**Figure 1:**
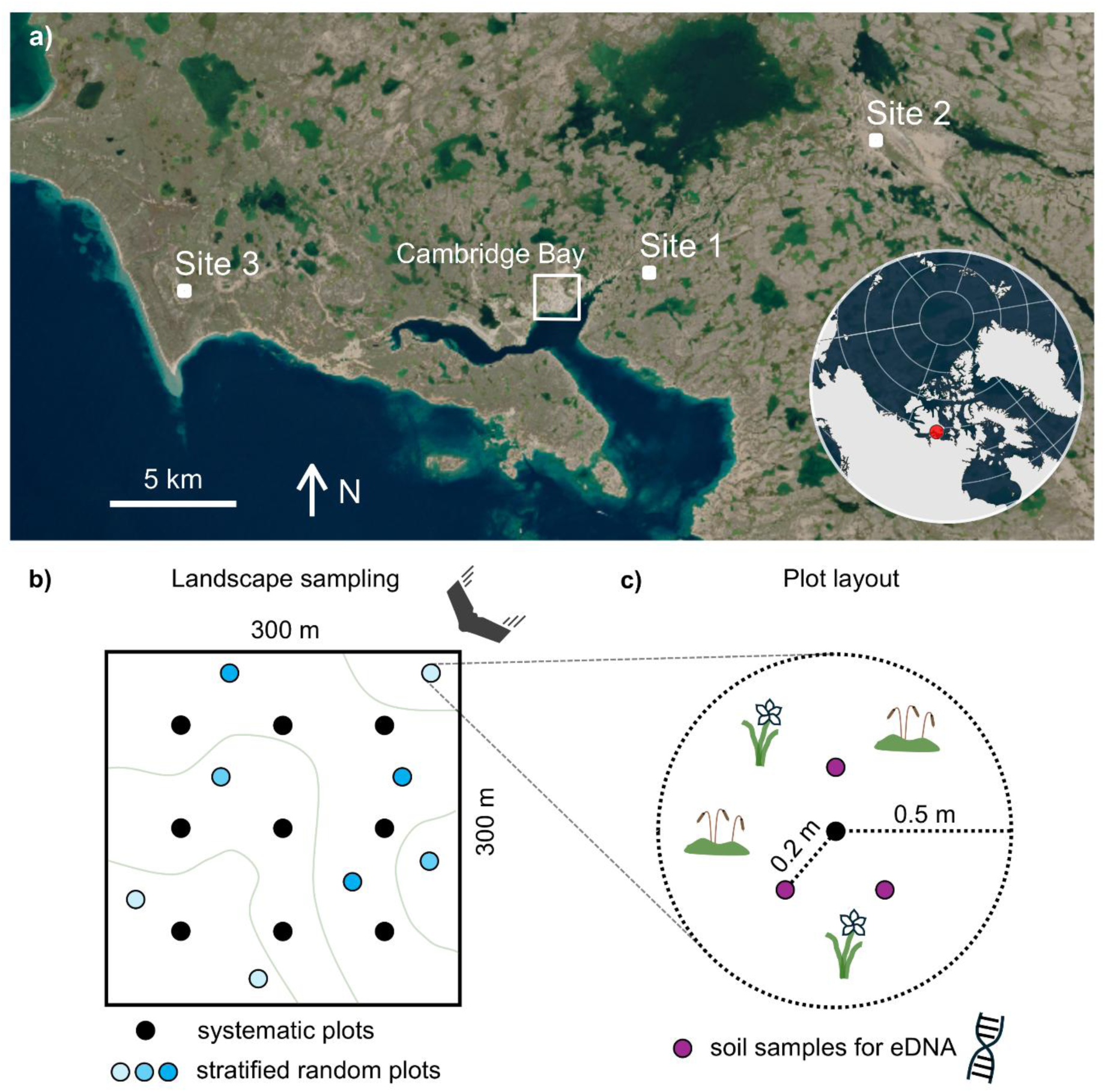
Location of study sites and sampling methods. (a) We studied three sites near Cambridge Bay, Nunavut, Canada. (b) We collected drone imagery and sampled 18 plots at each site, 9 in a regular grid pattern and 9 in a stratified random design based on vegetation cover. The dimensions of all sites were 300 m x 300 m. (c) For each plot, we obtained presence absence observations for all vascular and bryophyte species and collected three topsoil samples for eDNA metabarcoding. The individual plots were circular and had a radius of 50 cm. We collected the topsoil samples at 20 cm distance to the centre point of the plot, arranged in a triangle with its tip pointing North. Soil DNA was extracted from each sample as well as a pooled sample containing equal amounts of soil from all three samples in a plot. Unless otherwise stated, we report plot- and landscape-level detection rates based on all soil samples, including the pooled sample for each plot.

## Results

### High eDNA detection of vascular plants at landscape and plot scales

Of the 52 vascular plant species observed in the botanical surveys, 45 species were detected at least once with one of the two eDNA markers (trnL/ITS2). The markers were unable to distinguish some of the observed species at the species-level: 16 for trnL (Table S1) and 6 for ITS2 (Table S2).

We accounted for this limitation with a second, taxonomically harmonised comparison, for which we counted the affected species as detected by the eDNA method if the genus was detected by the respective marker. In this harmonised comparison, 48 of the species observed in the botanical observations were detected at least once (Table S3). Across all assessments, fewer species were detected with the trnL marker than with the ITS2 marker, but more species were detected if both markers were combined (Table S3). Three species observed in the botanical surveys were never detected with the eDNA method (at the species- or genus-level) despite being included in the reference database: *Equisetum arvense* L.*, Equisetum variegatum* Schleich. ex Weber & Mohr and *Tofieldia coccinea* Richardson (Table S3).

The mean eDNA detection rate for vascular plants at the landscape scale was 83% at the species-level, in reference to the botanical surveys (Figure 2a, Table S4). For the harmonised taxonomic comparison adjusted for maker limitations (species-level, and genus level where species was not detectable by a marker), the detection was 93% (Figure 2a, Table S4). When assessing the species only detected by one method, more species were detected by eDNA than by botanical surveys (Figure 2a, Figure S1).

**Figure 2:**
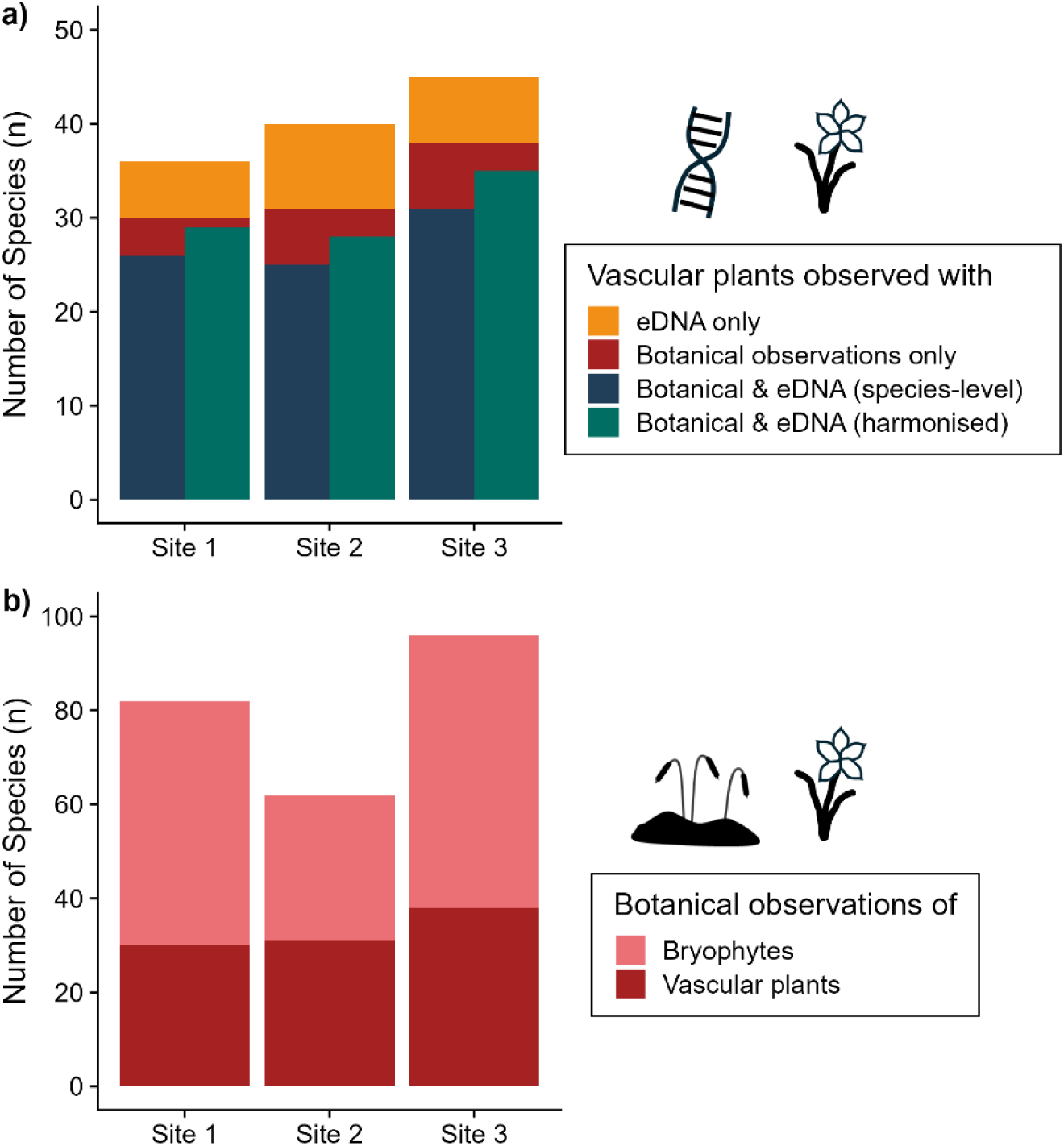
High eDNA detection of vascular plants at landscape-scales, while bryophytes dominated species pools. a) Number of vascular plant species observed at each site broken down by observational methods and their overlap. These include: 1) species only detected with eDNA; 2) species only detected with botanical surveys; 3) species detected with both botanical surveys and eDNA based on a species-level comparison; 4) species detected with both botanical surveys and with eDNA based on a taxonomically harmonised comparison, accounting for the limitations of the two eDNA markers in resolving all encountered species to the species level (i.e., only genus-level detection was possible). b) Vascular and bryophyte species richness for each site, derived from botanical surveys.

The mean eDNA detection rate at the plot scale was 73% for species-level and 90% for the harmonised taxonomic comparison adjusted for maker limitations (species-level, and genus level where species was not detectable by a marker) (Table S5). Like at the landscape scale, more species were detected by eDNA only at the plot scale than by botanical surveys only (Figure S2).

We carried out correspondence analyses to assess the ability of the eDNA method to capture eventual differences in the plant composition of the three landscapes. The analyses indicated distinct vascular plant communities at each site (Figure S3). The result was consistent, independent on whether only botanical surveys (χ^2^ = 133.30, p-value = 0.02) or eDNA detections (χ^2^ = 114.50, p-value = 0.03) were included. Species grouped in similar clusters for both analyses (Figure S3).

We also conducted a rarefaction analysis on respective subsets of our data, to assess the impact of the spatial sampling design (regular, stratified random), number of plots (1-9, 1-18) and type of observational method (botanical surveys, eDNA or combined) on capturing total species richness at landscape-scale. Rarefaction curves from regular grid plots approached the full reference richness more slowly than those from stratified random plots (Figure S4). The stratified random and the combined spatial sampling schemes approached the reference richness the fastest, reaching 80-100% of the reference richness with 6-9 sampled plots (Figure S4). However, for the regular grid sampling design, species richness accumulated faster for eDNA detections than botanical observations. No difference was observed in the stratified random sampling design (Figure S4).

### Bryophyte species outnumbered vascular plant species, but were poorly detected by the generic ITS2 marker

In the botanical observations and across all landscapes, bryophyte species made up on average 58% the total plant species richness at the landscape scale (Figure 2b) and 49% at the plot-scale, where it exceeded the vascular richness in 28 out of the 54 plots. The landscape scale detection for bryophyte richness using the generic ITS2 plant maker and non-customised reference database (DS-BITSR) was very low: 14% at the species level and 22% at the genus-level (Table S6). Plot-level detections were even lower - only 12 of the 67 bryophyte species observed in the botanical surveys were detected at least once with the eDNA method (Table S7).

### Spectral variability predicts plot-level plant diversity

Drone-derived spectral variability (CV) of multispectral reflectance was strongly correlated with the combined plot-level richness of vascular plant and bryophyte species derived from botanical surveys (Pearson’s r = 0.63, p < 0.001, Figure 3). The spectral variability of the plots was subsequently a significant linear predictor of combined plant richness, vascular plant richness, and bryophyte richness (Tables S8-10). The corresponding linear models explained 40%, 33%, and 21% of the variation in these species’ richness measures, respectively (adjusted R²). Plot spectral variability aligned with the spatial patterns in spectral variability (cold and hot spots) within the sites (Figure S8).

**Figure 3:**
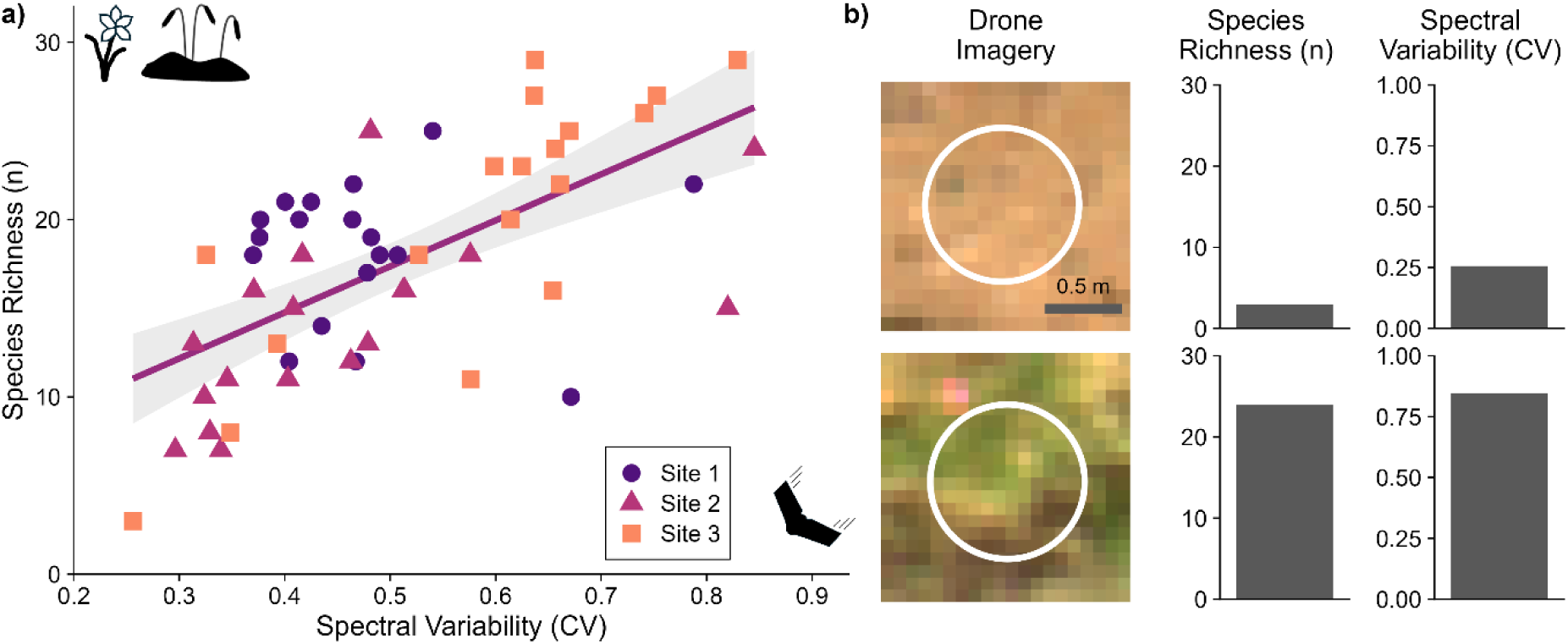
Spectral variability and species richness correlated at the plot level. a) Scatterplot showing the relationship between spectral variability (CV) and plant species richness for the plots, based on botanical surveys and including both vascular plants and bryophytes. The trend line shows a linear model between the plot-level spectral variability and species richness (Table S8). b) Examples of two study plots with a low (upper row) and a high spectral variation (lower row), including (left-to-right): a true colour rendering of the multispectral drone imagery (resolution: ∼ 8-9 cm) with the plot outline shown in white, plot-level species richness based on botanical observations including both vascular plants and bryophytes, and the spectral variation (CV) for the plot based on the multispectral drone imagery.

We used predictions from the linear model for the combined vascular plant and bryophyte species diversity (Figure 3, Table S8) to create (1 m x 1m) maps of the estimated plant diversity across the study sites, using spectral data alone (Figure 4). Areas with a high predicted plant species diversity in the maps generally coincided with wetter habitats, such as drainage channels, polygonal troughs and low-lying areas (Figure 4). Areas with a low predicted plant species diversity coincided with drier habitats, such as elevated rocky fields and sandy dunes (Figure 4).

**Figure 4:**
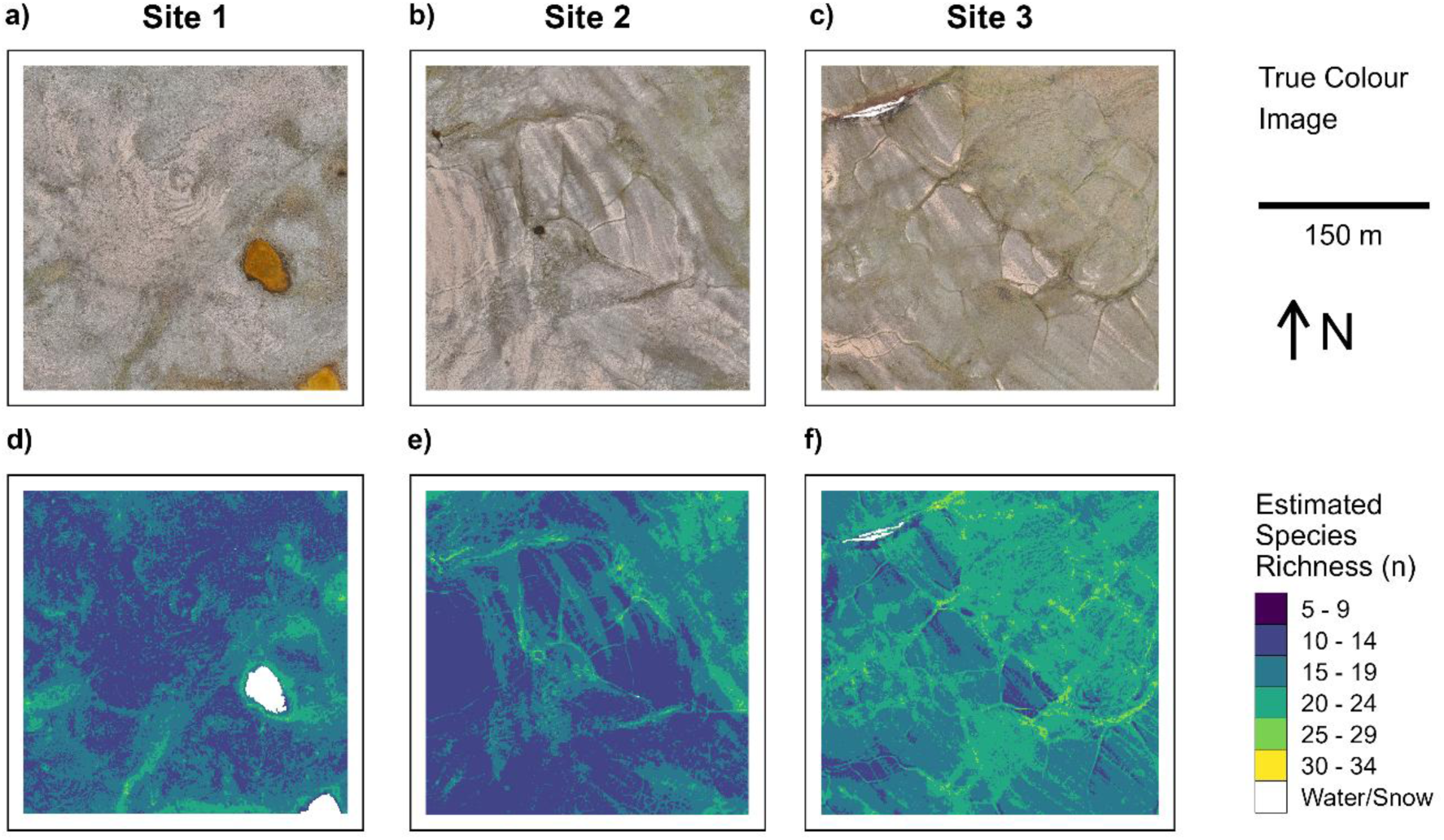
Maps of estimated species richness illustrate how plant diversity is distributed across the landscapes. a)-c) True colour drone imagery of the study sites. d)-f) Fine-scale maps (1 m x 1 m) of estimated plant species richness derived from the linear model shown in Figure 3. Predictions from the linear model were rounded to the nearest integer and then grouped into classes representing intervals of five species. Classes were visualised rather than continuous predictions to emphasize that the prediction represent patterns rather than exact local counts. The model residual standard error was approximately five species (4.75).

## Discussion

We assessed whether eDNA metabarcoding and drone-derived spectral diversity can support botanical surveys in Arctic tundra vegetation. Soil DNA metabarcoding showed strong agreement with conventional botanical surveys for vascular plants and preserved broad community composition patterns across the studied landscapes. In contrast, bryophytes, despite contributing substantially to landscape-scale richness, were poorly captured by the generic plant ITS2 marker. Drone-derived spectral diversity explained a substantial proportion of variation in plot-level species richness, facilitating mapping of biodiversity across the landscapes. Together, these findings show that eDNA metabarcoding and multispectral drone imagery can complement botanical surveys in Arctic tundra ecosystems, where logistical and capacity constraints frequently limit the spatial extent of conventional monitoring.

### eDNA detection worked well for vascular plants

Soil DNA metabarcoding performed well for vascular plants, with detections closely matching botanical survey and retaining the main community composition signal across the study landscapes. This supports the use of soil DNA as a reliable proxy for vascular plant composition in low-stature tundra vegetation and is consistent with previous work showing that soil and sediment DNA can reflect Arctic and sub-Arctic plant communities [14,26,35] and with studies from other biomes including open, low-biomass systems such as grasslands and heaths [17,18,36,37]. The key task is now to operationalise the method using standardised protocols and simplifying procedures ready for broad-scale deployment in the field even by non-experts.

Sampling design remains an important consideration for operational use. In our study system, a stratified random design with approximately nine plots per landscape would likely have captured much of the vascular plant diversity, but the optimal effort will depend on vegetation heterogeneity, sampling grain and monitoring objectives [38,39]. As with botanical surveys, rare species remain difficult to detect, particularly when they occur at low abundance, have patchy distributions or contribute little DNA to the soil pool [40]. Increased replication, targeted sampling of rare habitats, careful laboratory practice and stringent field protocols will therefore be important if the aim is to improve the detection of rare or cryptic taxa [38,41,42].

Although we used both ITS2 and trnL, adding trnL provided limited additional benefit. ITS2 generally offers better taxonomic resolution, while trnL provides only genus-level assignments for many taxa [34,32,37,36] thereby contributing less to species-level biodiversity assessment. Our findings therefore support the conclusions of Parisy et al [14] that for biodiversity surveys of Arctic vascular plant communities, ITS2 alone may provide the best balance between cost, effort and taxonomic information, although this trade-off should be reassessed in relationship to each specific study system and monitoring goals.

A key reason for the strong performance of the metabarcoding approach for the vascular plants was likely the carefully curated reference database. Accurate taxonomic assignment depends heavily on the completeness and validation of sequence libraries [37,43,44]. Continued efforts to build well-documented reference databases for Arctic vascular plants, will be essential for making soil DNA metabarcoding operational at scale. These could build on past efforts such as PhyloNorway [45], be coordinated by Arctic conservation organisation or research networks (e.g., Conservation of Arctic Flora and Fauna, Circumpolar Arctic Vegetation Initiative) and be integrated with ongoing local national or international initiatives (e.g., BIOSCAN-Canada). The resulting data could subsequently be made available through existing platforms such as BOLD [46] or as dedicated Arctic plant barcode datasets.

### One-size did not fit all - generic plant markers did not work well for bryophytes

In contrast to vascular plants, bryophytes were poorly detected using the generic plant ITS2 marker. This is important because bryophytes can represent a substantial component of species richness at the landscape scale (as in our case) and play key ecological roles in Arctic tundra ecosystems [24]. The low detection of bryophyte species in our study likely reflects amplification biases towards vascular plants in the generic ITS2 marker as well as gaps in the reference database that we used.

Bryophyte-specific markers may overcome low amplification with generic markers [23,47]. At the time of designing our study, we were not aware of the ITS-BRY primers [48] used in DS-BITSR, and our evaluation of bryophyte diversity was added post-hoc. Given that the taxonomic resolution among the bryophyte taxa with reference sequences in our study was not inherently poor, the targeted markers with higher amplification rates could improve detection success substantially. Nonetheless, at large spatial scales and for diverse species pools, multi-marker assessments may be required to resolve all bryophyte taxa at the species-level [23,49].

Continued development of the molecular methods used in our study may further facilitate higher detection rates for bryophytes. This may include, for example, increased sequencing depth and greater replication [38,50]. However, these approaches will also need to be balanced against higher costs and more stringent controls to counter the increased risk of false detections from contamination and sequencing artefacts [41,50].

To realise the full potential of eDNA metabarcoding for bryophyte detection, continued investment in both molecular tools and classical taxonomy is needed. DS-BITSR was lacking reference sequences for 14 of the species that we encountered in our study as well as Arctic representatives for many taxa, illustrating the need to further reference collection efforts. Finally, while reference databases require accurately identified voucher material, we would like to highlight that taxonomy extends beyond the pure act of labelling of specimens, forming a critical component of the study of biodiversity [51].

### Spectral diversity predicted plant diversity

Drone-derived spectral diversity explained a substantial proportion of the plot-level species richness in our study, thus supporting the spectral variation hypothesis [28] for Arctic tundra vegetation at the study sites. Evidence for the hypothesis across ecosystems is mixed and appears to depend on ecosystem type, vegetation structure, spatial and spectral resolution, as well as the biodiversity metrics considered, thus requiring a context-specific approach [31,52].

The strength of the relationship between spectral diversity and plant diversity in our study may partially reflect the fine spatial resolution of our drone imagery. Arctic tundra vegetation varies at sub-metre scale and drone imagery, unlike the coarser scale satellite imagery, can capture this variation [13,27]. In addition, the comparatively simple vertical structure of tundra canopies may reduce artefacts such as shadows [31] and directly expose the species present to the nadir view from the drone. While non-vegetated surfaces can obscure the signal from plant diversity in remotely sensed imagery [53], the uniform background of the sparsely-vegetated plots may have strengthened the observed relationship. Unvegetated areas were largely covered by the same light-coloured rock common around Cambridge Bay (Figure 4), whereas patches of vegetation likely contributed additional spectral variability. Finally, the explained variance in our models was higher when both vascular plants and bryophytes were included. This is plausible, as bryophytes formed a non-negligible part of both diversity and cover of the study plots, but the generalisability of this observation remains to be tested across multiple tundra types.

Finally, the drone-derived spectral variability maps may not only provide a useful tool for identifying diversity hotspots in the landscapes [sensu 54] but could also serve as critical data inputs for testing hypotheses on the drivers of plant biodiversity in tundra systems, such as microclimate, hydrology and topography [sensu 55]. For all applications, it will be key to anchor the spectral variability maps to in situ observations and to validate and quantify the relationship between spectral diversity and plant diversity in the given context [31,52].

### Practical considerations: speed, efficiency and resources

A major motivation for using emerging technologies in Arctic monitoring is the difficulty of carrying out conventional botanical surveys in remote settings. Soil sampling was rapid in the field compared to the full botanical surveys (in our case: 15 min soil collection vs. 54 min botanical survey, averages based on a sample of 6 plots), but the gains in field efficiency were partly offset by laboratory processing, sequencing, and bioinformatics, all of which contribute to the overall costs and turnaround time [41,56]. Molecular methods therefore do not necessarily reduce total effort, but instead redistribute it from field taxonomy to standardized sampling and laboratory analysis [15,56].

The greatest near-term opportunity for soil DNA may be to extend the reach of expert botanical surveys [57,58]. Standardized sampling kits could allow non-specialists, local collaborators or community monitoring programmes to collect soil samples across larger areas, for example, during the International Polar Year 2032/33. At the same time, a smaller number of conventional vegetation surveys could provide calibration and validation. Such hybrid designs could improve spatial coverage while retraining the ability to interpret the spatial and temporal signal in the soil DNA based on the field-based botanical data [40]. Standardised protocols [57] and kits [59] could greatly enable these efforts. For targeting rare and cryptic taxa, these protocols and kits should provide particular consideration for providing clear instructions for single-use sampling tools and strict contamination-control procedures [41].

Drone-based monitoring also provides clear opportunities: The cost and technical barriers associated with multispectral drone surveys are continuously decreasing, reducing sampling times and improving accessibility [60,61]. This creates strong potential for community-based drone monitoring, if data collection follows standardized protocols and imagery is archived in centralized repositories. Earlier standardization efforts, such as from the High Latitude Drone Ecology Network (https://arcticdrones.org), and open source web hosting such as Greenland Drone Explorer [62] and its database could provide useful starting points for the collecting and hosting of such dataset in the long-term.

Overall, we believe that neither eDNA metabarcoding nor drone monitoring should be viewed as replacements for botanical surveys. Instead, their value lies in complementing field-based expertise, increasing spatial coverage and helping scale biodiversity monitoring across extensive Arctic landscapes that are difficult to monitor.

## Conclusions

The Arctic is changing rapidly, yet many regions still lack robust biodiversity baselines for plant diversity. This limits our ability to detect ecological change, understand its consequences for ecosystem function and anticipate feedbacks to global change. Our study shows that soil DNA metabarcoding and drone-derived spectral diversity are ready to be deployed at scale, providing useful additions to the plant-monitoring toolbox. Soil metabarcoding was readily deployable for estimating vascular plant diversity, while drone imagery captured variation in species richness across and within landscapes at the transition between the High and Low Arctic. Bryophyte metabarcoding was less successful with the generic plant markers, but targeted marker development offers strong potential, particularly for these cryptic taxa. The next step is therefore to move from proof of concept toward operational monitoring frameworks in which botanical surveys, eDNA metabarcoding and drone imagery are combined to scale up biodiversity assessments across the rapidly changing Arctic.

## Acknowledgements

This research was conducted on the traditional homelands of the Inuit in the Kitikmeot region of Nunavut in Inuit Nunangat. We acknowledge and respect the deep connections that the people of the region maintain with these lands, waters, and wildlife. We would like to thank the Kitikmeot Inuit Association and the Community of Cambridge Bay. We are grateful for the opportunity to visit and conduct research on these lands.

We would also like to thank the Canadian High Arctic Research Station (CHARS) and Polar Knowledge Canada for their support of our research, including the logistical support, which was provided in-kind. This includes the whole CHARS team with special mentions to David Hik, Martin Leger and Nicolas Nantel-Frontier. We would also like to thank Jesse Jorna for methods advice and fieldwork assistance.

Funding for this research was provided by the Swiss Polar Institute Exploratory Grant SPIEG-2022-001 and the University of Zurich.

This research was conducted under the following research permits: Kitikmeot Inuit Association certificate of exemption for land use permit KTX123X017, Nunavut Territorial Parks Use Permit 2023-01 PU, Nunavut Scientific Research License 04 023 23N-A, Nunavut Wildlife Research Permit WL2023-042, and the Transport Canada Special Flight Operations Certificate for Remotely Piloted Aircraft Systems No: 5814-413/18.

We used generative Artificial Intelligence to assist with coding, literature review, writing and editing. Tools used included GitHub Copilot (multiple versions, as integrated in Microsoft Visual Studio Code), Microsoft Copilot (multiple versions, as integrated in Microsoft Office 365), Google Gemini (Pro 3.1 and Flash 3.6). Any content generated was carefully verified by us, including the careful quality control and debugging of code.

## Methods

### 1. Study location and site selection

We chose three study sites (“landscapes”) of approximately 300 m x 300 m near Cambridge Bay on Victoria Island, Nunavut, Canada (Figure 1a, Table S11). Cambridge Bay is the location of the Canadian High Arctic Research Station (CHARS), which provided the logistical base for this research. The climate in Cambridge Bay is cold and dry, with a mean annual temperature of –13.1 °C and precipitation of 150.4 mm; the mean July temperature and precipitation are 9.4 °C and 28 mm, respectively [63]. The study sites fall within Subzone D of the Circumpolar Arctic Vegetation Map [64,65], defined by a vegetation cover of 50–80% dominated by herbaceous and dwarf shrub layers between 10–40 cm tall. A recent vascular plant flora by Saarela et al. [66] provides an in-depth overview of the vegetation on Victoria Island. We selected the locations of the three sites to maximise variation within a 50 km radius from Cambridge Bay, following along an approximate transect from the coast inland to the southern slopes of the esker in Ovayok Territorial Park (Figure 1a). The average elevation above sea-level is approximately 17 m for Site 1, 79 m for Site 2 and 49 m for Site 3. The three sites were placed so that the sides of each 300 m x 300 m square were aligned north-south and east-west.

### 2. Plot locations and sampling of the landscapes

At each site, we sampled 18 plots split into a regular grid and stratified random sample of 9 plots each (Figure 1b). We generated the plot locations for both the regular grid and stratified random samples using a spreadsheet on a tablet computer in the field. We took the regular grid sample along a grid of 3 x 3 plots with 100 m spacing, with grid lines aligned north-south, and east-west and the grid centred on the centroid of the site (Figure 1b). For the random stratified sample, we conducted a visual classification of the land cover of the landscape (3-5 classes) upon arrival at the location. We then generated fully random coordinates within the boundary of the site and walked them off one-by-one. Our target was to distribute the 9 stratified random plots proportionally across the land cover classes based on the total cover of each class at the site. If we reached a random location that was in a class that required a sample, we established a plot. If the land cover class at the location was already sufficiently sampled, we either a) discarded the coordinate and moved on to a new random location or b) picked a patch of the nearest land cover class that still required sampling, walked to the centre of that patch in a straight line and generated a random number of steps in north-south, east-west direction to establish the location of the plot. This process was repeated until all land cover classes were approximately proportionally sampled. To avoid placing plots too close to each other, we discarded any random coordinates that fell within 10 m of an already established plot (regular grid or random). We also discarded any random location that was covered by open water or pure rock.

### 3. Plot layout and botanical observations

The sampled plots were circular with a 0.5 m radius (Figure 1c). For the botanical observations (species presence), we pinned a string of 0.5 m length into the centre of the plot, rotated it clockwise 360° and recorded all new vascular plant, moss and liverwort species that the string intersected with. Where the identification in the field was not possible (especially for the bryophytes), we collected a sample specimen for later identification in the lab at the Canadian High Arctic Research Station. Bryophyte (Bryophyta and Marchantiophyta) identification used both stereo and compound microscopy up to 400x magnification and followed Flora of North America [67] and [68] for taxonomy, and [69] for nomenclature. For the vascular plants, we matched our nomenclature and taxonomy to [66]. While we recognise that lichen also form an important part of the biodiversity in tundra ecosystems, we did not include them in our study due to lack of taxonomic expertise in the study team for this group of organisms.

### 4. Drone data collection, geolocation and processing

We generated multispectral reflectance maps of each site using MicaSense RedEdge MX sensors mounted on eBee X drones (EagleNXT, Allen, Texas, USA). The sensor had the following bands: blue 465-485 nm, green 550-570 nm, red 663-667 nm, red-edge 712-722 nm, and near-infrared 820-860 nm. We took calibration images of the reference panel provided by MixaSense (serial number: RP04-1931264-OB) before and after each flight. We post-processed the geolocation timestamps for images to centimetre accuracy based on correction data from a Reach RS3 dGNSS receiver (emlid, Budapest Hungary) acting as a base station near CHARS. We mapped the plot locations, site perimeters and 5 ground control points (GCPs) for each site to centimetre accuracy using a second RS3 unit. We processed the drone data using the multispectral template in the photogrammetry software Pix4DMapper v4.10.1 (Pix4D Prilly, Switzerland). We used the best calibration image and the information from the MicaSense RedEdege MX downwelling light sensor for radiometric calibration. We used four GCPs for georeferencing in the processing and keeping one GCP aside as a check point. We output the reflectance maps at the native ground sampling distances; these were between 8-9 cm per pixel. Details on the geolocation accuracy are provided in Table S12.

### 5. Soil DNA metabarcoding

#### 5.1 Topsoil collection and processing

We collected topsoil for DNA metabarcoding in three locations of each plot (Figure 1c). The three locations were evenly spaced in a circle with a 20 cm radius, starting with sample 1 in the north of the plot and continuing clockwise with sample 2 (SE), and 3 (SW). We removed all living vegetation cover and litter at the location and used stainless-steel spatulas to collect 40-50 ml of soil in a sterile 50 ml centrifuge tube. We sampled the topsoil at a depth of up to 5 cm where possible, mixing the organic and inorganic soil horizons where available. Where no topsoil was available to that depth (e.g., due to a rock) we moved to the closest spot with soil or sampled laterally outwards from the original location. The soil samples were placed in a cooler and returned to the lab, where they were either frozen (at - 20 °C) for longer storage (2+ days) or cooled (at 4° C) for short term storage (1-2 days) depending on when the DNA extractions were planned.

#### 5.2 Vascular plant reference collection

We collected plant reference specimens to build a DNA reference library for our study. For each plant encountered in our botanical observations, we collected leaves or whole specimens for DNA extraction. We collected these samples in paper bags and left them to dry until we extracted the DNA. We only used fresh material in the case of *E. angustifolium*, *S. oppositifolia* and *C. tetragona* as the tissue did not have enough time to fully dry after collection. Specimens were collected preferably from within the plots or close by.

#### 5.3 DNA isolation, amplicon libraries and sequencing

We isolated DNA using the QIAGEN Power Soil Pro (soil samples) and Plant Pro (reference specimens) kits in the laboratory at CHARS following the manufacturer’s instructions. For the soil samples, we isolated DNA from a subsample of each sample containing approximately 250 mg of soil (mean 253 ± 61 mg SD). Soils were either fresh (previously chilled) or thawed (previously frozen) when subsampling and were kept chilled until the DNA isolation (< 24 h). For the plant reference specimens, we sampled 25-30 mg of tissue. We prioritised leaf tissue, where available, but included stems or flowers if these could not be separated or if too little material was available. The isolated DNA were frozen and transported to Switzerland.

Amplicon libraries were generated and sequenced by Microsynth (Balgach, Switzerland). Soil and plant samples were processed using the same workflow. Amplicon libraries were generated for two primer pairs: 1) generic ITS2, consisting of the forward primer ITS-S2F “ATGCGATACTTGGTGTGAAT” [32] and the reverse primer ITS4 “TCCTCCGCTTATTGATATGC” [33], and 2) trnL, consisting of the forward primer trnL-g “GGGCAATCCTGAGCCAA” and the reverse primer trnL-h “CCATTGAGTCTCTGCACCTATC” [34]. Samples were diluted to a standardised concentration of 20ng/µl DNA (100 ng input into the PCR) and amplified using a two-step PCR based on Microsynth’s “soil fast” protocol (HOT FIREPol polymerase from Solis BioDyne, Tartu, Estonia). The cycle conditions for the first step were (1x98°C/2’; 20x[98C°/10’’; 65C°/10’’; 72C°/60’’],72C°/3’) and for the second step (1x95°C/12’; 15x[95C°/20’’; 60C°/30’’; 72C°/60’’],72C°/8’). PCR libraries were sequenced using Illumina NovaSeq and a 500 cycles kit.

#### 5.4 Inference of amplicon sequence variants

We processed the raw sequencing reads using DADA2 v1.40.0 [70]. First, we removed the primer sequences using cutadapt [71]. We then quality filtered and trimmed the reads (maxN = 0, maxEE = c(2, 2), truncQ = 2, minLen = 10), dereplicated them, and inferred amplicon sequence variants (ASVs) using the DADA2 algorithm. We merged the paired reads requiring perfect overlap agreement (minOverlap = 12, maxMismatch = 0) and removed chimeric sequences using the removeBimeraDenovo consensus approach. We carried out further denoising during the taxonomic assignment as described below.

#### 5.5 Reference databases

For the vascular plant species, we curated a two-reference database (ITS2 and trnL) specific to this study. Our objective was to include at least one reference sequence per marker for each species observed in our botanical surveys. We started by using the sequences generated from the individual reference specimen collected in the field. Following the ASV inference as described above, we excluded any ASVs that made up less than 10% of the total count for a given sample and removed any ASVs deemed too short for the respective marker (less than 160 bp for ITS2 and 10 BP for trnL). We quality controlled the remaining ASVs using DS-VASCAN [72], BOLD [73], NCBI [74] or Willerslev et al. [35], removing any ASVs that returned a match contradicting the in-field ID. Based on our collection of reference specimens (total 52), we were able to obtain reference sequences for 40 and 38 species for ITS2 and trnL, respectively. For the 12 missing species for ITS2, we obtained reference sequences from BOLD, carefully selecting reference sequences from known authorities and those including a photograph. We gap-filled the 14 missing species for trnL from Willerslev et al. [35]. The final trnL and ITS2 reference databases included all 52 vascular plant species that we observed in the field.

For the bryophyte species, we used the Canadian reference collection (ITS2) for Bryophytes DS-BITSR [75; downloaded from BOLD on 2026-06-09 at 13:33 CEST]. This version of DS-BITSR included 53 of the 67 bryophyte species that we observed in the field.

#### 5.6 Taxonomic assignment for metabarcoding

We assigned the taxonomy to the ASV inferred from the soil samples based on the reference databases and a least common ancestor approach.

For the vascular plants and bryophytes with ITS2, we first excluded all ASVs shorter than 140 bp. We then ran a local BLAST search (minimum alignment 140 bp, minimum match 95%) against our reference database (vascular plants) or DS-BITSR (bryophytes). For each ASV we selected the matches with the highest bitscore and then assigned the taxonomy using the dynamic least common ancestor approach as follows. If the top bitscore matched only one species and the match was > 98% identity, then we assigned the ASV to the species. If multiple species were tied for the top bitscore and all belonged to the same genus, then we assigned the ASV to the genus. Any ASV fulfilling neither of these criteria received no assignment and was discarded.

For the vascular plants with trnL, we excluded all ASVs shorter than 10 bp and then ran a local BLAST search against our reference database (strict alignment, minimum match = 95%, word size = 7, evalue > 1000, qcov_hsp_perc = 100). We only kept matches with 100% identity. For each ASV we selected the matches with the highest bitscore and then assigned the taxonomy using the dynamic least common ancestor approach as follows. If multiple species were tied for the top bitscore and all belonged to the same genus, then we assigned the ASV to the genus. Any ASV fulfilling neither of these criteria received no assignment and was discarded. We chose the stricter filtering and assignment for trnL compared to ITS2 to adapt the method to the shorter fragment length and lower taxonomic resolution of the marker.

The genetic markers could not resolve all taxa to the species level, and the realised size of our reference databases did not match the true number of species in each database. To assess the level of species confusion between each marker, we ran the reference sequences through the dynamic least common ancestor assignments as described above, testing each database against itself. For vascular plants, the ITS2 marker was unable to tell apart 3 species pairs in the genera *Carex*, *Eriophorum* and *Salix*, resulting in genus only assignments for the corresponding 6 species (Table S1). For vascular plants, the trnL marker was unable to tell apart 2 species pairs (*Eriophorum, Oxytropis*), one group of 4 species (in *Salix*) and one group of 8 species (in *Carex*), resulting in genus only assignments for the corresponding 16 species (Table S2). For the bryophytes, the ITS2 marker was unable to discern 2 species pairs (in *Brachythecium* and *Campylium*) amongst the observed bryophytes (Table S13). In addition, the marker was unable to distinguish 8 species (*Brachythecium acutum* (Mitt.) Sull. ex Austin, *Drepanocladus brevifolius* (Lindb.) Warnst.*, Hygroamblystegium varium* (Hedw.) Mönk., *Lewinskya speciosa* (Nees) F. Lara, Garilleti & Goffinet, *Myurella tenerrima* (Brid.) Lindb., *Plagiomnium ellipticum* (Brid.) T.J. Kop.*, Ptychostomum pseudotriquetrum* (Hedw.) J.R. Spence & H.P. Ramsay, *Tetraplodon mnioides* (Hedw.) Bruch & Schimp.) from species that we did not observe but are present in DS-BITSR, resulting in genus-level assignments for these taxa. The result is a theoretical genus-only detection for 12 bryophyte species.

#### 5.7 Denoising and quality control of ASVs counts

Two of our extraction controls had a very low count for ASVs (2 and 1 different ASV IDs, respectively). The count number for these cases was well below 0.1%-2% - the crosstalk range for Illumina NovaSeq and we interpreted these counts as crosstalk. Control “CJ23079” contained a count of 73 for ITS2 ASV ID 1 (“Dryas integrifolia”) and a count of 3 for trnL ASV ID 2 (“Salix sp.”), the maximum counts for these ASVs in any sample were 48092 and 102823, respectively. Control CD230723 had a count of 5 for trnL ASV ID 1 (“Dryas integrifolia”), the maximum count for this ASV in any sample was 102040. As a precautionary measure, we subtracted the number of counts found in the extraction controls from all samples that contained the respective ASVs. This had no effect on any of the detections and subsequent analyses. Finally, we removed all ASVs from a sample that had a count of less than 5.

We further assessed the distribution of the ASV counts in each sample to identify unexpected patterns and potential cross-contamination. To this end, we visualised the summed counts for each taxon and grouped these by the sampling date (Figures S6-S8). Overall, we observed no patterns that were inconsistent with our botanical observations or known limitations of the markers. See Supplementary Text “Quality Control of ASV counts” for further details. However, we cannot completely rule out false detections from further crosstalk [76] or potential cross-contamination not detected in our blanks.

#### 5.8 Presence data and merging of subsamples

To derive presence data from the metabarcoding analysis, we counted any taxon as present in a sample if the count of at least one ASV associated with the taxon exceeded zero. To aid with future refinements of the method, we calculated the agreement amongst the three true subsamples in each plot, as well as the agreement of the pooled subsample with the three true subsamples. However, for the analysis presented in the manuscript, we merged the presence-absence observations from all samples (3x true and 1x pooled) using all information available.

### 6. Statistical analyses

#### 6.1 Taxonomic comparison between botanical surveys and eDNA detections

We used species presence and species richness as primary measures for our comparison between the botanical surveys and eDNA detections, with the botanical surveys serving as the reference (“ground-truth”) for all comparisons. As the eDNA methods were unable to resolve some taxa to the species-level, we carried out two comparisons: First, we assessed the agreement between the two methods at the species-level. For the eDNA detections, a species was counted as present at a site or plot, if it was detected by at least one of the markers. Second, we assessed the agreement between the two methods using a taxonomically harmonised comparison that accounts for the lower taxonomic resolution of the genetic markers. The taxonomically harmonised comparison followed the species-level comparison for all species except those for which a marker could not resolve the taxa to the species-level. For these species, we scored a match between the botanical survey and the eDNA detections if the genus was detected by the respective marker. We then calculated the detection rates for each method at the plot and site scales relative to the botanical surveys.

#### 6.2 Correspondence analysis and rarefaction curves for sampling effort

To assess whether the botanical surveys and eDNA method capture the same signal in the community composition of each site, we carried out two correspondence analyses: one using the observation from botanical surveys and one using the eDNA detections. Here, we used the number of plots in each site in which a species was observed / detected as a measure for abundance.

We also assessed the impact of the sampling effort (number of plots sampled) at each site on the observed species richness using rarefaction curves. We had two aims: a) assess whether our sample contained enough plots, and b) assist with informing future choices of sampling effort. We sampled the rarefaction curves three times at each site (plots from the regular grid only, plots from the stratified random sampling only, a random combination of plots from regular grid and stratified random sampling) using the plots as sampling units. For the random combination, we sampled 100 unique combinations for 1-18 plots and calculated the number of species observed. In addition, we included both botanical and eDNA surveys in this sample, but a sample only ever contained one of the two survey types for a given plot. Our rationale for including the random combination of plots and methods was to assess the potential of a hypothetical dataset that is a mix of all observational methods. We used the total species richness for all botanical surveys from all plots (both sampling schemes) at a site as the reference for all comparisons.

#### 6.3 Spectral variability analysis and maps

To test whether spectral variability was associated with species richness in our plots, we extracted the reflectance values from the drone-derived reflectance maps - across all bands (n = 5) and for all pixels (8-9 cm) within each plot’s perimeter (50 cm). We then calculated the spectral variability of each plot as the coefficient of variation of the reflectance across all bands and pixels (CV_reflectance_ = SD_reflectance_ / µ_reflectance_). We tested for correlation (Pearsons) between CV_reflectance_ and the species richness (botanical surveys only) of each plot and fit three simple linear models (species richness ∼ spectral variability) including: 1) vascular plants and bryophytes, 2) vascular plants only, and 3) bryophytes only. We generated spectral variability maps for each site and predicted species richness based on the simple linear model predicting the combined vascular plant and bryophyte richness. We generated the spectral variability maps from the drone-derived multispectral reflectance maps by aggregating them to 1 m x 1 m (approximately the size of our plots) and calculated the CV_reflectance_ as the value of the aggregated pixels. Next, we used the linear model (1) to predict species richness across the sites. The spectral variability maps were cropped to the extent of each site.

### 7. Software

All analysis were conducted in R v4.6.0 [77], using the following core packages for data processing and visualisation: tidyverse v2.0.0 [78], dada2 v1.40.0 [70], biostrings v2.8.0 [79], terra v1.9-27 [80], ggplot2 v4.0.3 [81] and cowplot v1.2.0 [82]. All code and data are available via the links provided below, including a renv lockfile with a snapshot (complete list) of all packages and versions used for the analysis.

## Author Contributions

Conceptualisation: JJA and GS. Data Curation: JJA. Formal analysis: JJA. Funding acquisition: JJA ad GS. Investigation: JJA, DO and EC, Methodology: JJA, GS, DO, EC, GV, BF. Project administration: JJA. Resources: JJA, GS, EC. Software: JJA. Validation: JJA. Visualisation: JJA. Writing – original draft: JJA. Writing – review and editing: JJA, GS, DO, EC, GV, BF.

## Data Availability

All data required to replicate the analyses presented in the manuscript are available on Zenodo [83] https://doi.org/10.5281/zenodo.24555101, including botanical observations, DNA sequences, drone-derived multispectral reflectance maps and auxiliary data. Please note that files are embargoed until publication of the manuscript in a scientific journal. The files have been made available to the reviewers using a dedicated link. The code required to re-generate that analysis is available via the following GitHub repository (https://github.com/jakobjassmann/eDNAtundra) and will be archived on Zenodo upon publication of this manuscript in a scientific journal, at which time a DOI will also be provided.

