## Supplementary Materials for "Combined eDNA and spectral variability facilitate rapid assessment of plant diversity in Arctic tundra landscapes"

40530 Göteborg, Sweden; E- Mail: jakob.assmann@gu.se


#### Content


| | |
|---|---|
| Tables | 2 |
| Figures | 9 |

#### Quality control of ASV counts

Generally, patters were as expected: common species showed high counts, while less common species were present in individual samples and often consistently detected by two or more samples in each plot. While bryophytes were generally low in counts and frequency (Figure S8), eight vascular plant taxa had notably high counts and frequencies compared to the remainder of the taxa (Figures S6-S7). Of these, *Bistorta vivipara*, *Carex rupestris*, *Dryas integrifolia* / sp., *Oxytropis maydelliana*, *Salix arctica* / sp. and *Saxifraga oppositfolia*, are highly abundant at the sites and ASVs showed strong agreement with our botanical observations (Figure S1 and S6-S7). However, the counts for *Arctagrostis latifolia* and – to some degree - *Pedicularis lanata* were less consistent with our botanical findings (Figure S1). *Arctagrostis latifolia* was mainly detected through trnL (Figure S7) for which it shares a common barcode sequence with other members of the Pooideae_GROUP_1 defined by (Willerslev et al., 2014) likely reflecting a general abundance of Poa DNA in the environment. *Pedicularis lanata* on the other hand was difficult to identify in the field, as we often encountered young *Pedicularis* plants without sufficient characters for identification, it is not unlikely that multiple individuals were missed or that there was an abundance from DNA, e.g. through the seed stock, in the soil.

### Tables

**Table S1:** Taxonomic confusion of species at for the ITS2 marker. The marker cannot distinguish between these species within the genus. Detection for these species is only possible at the genus level. For the matching in the harmonised taxonomic comparison these species were counted as “detected” with eDNA if the genus was detected at a given plot or site using ITS2.

| genus | species |
| --- | --- |
| *Carex* | *Carex aquatilis* |
| | *Carex bigelowii* |
| *Eriophorum* | *Eriophorum angustifolium* |
| | *Eriophorum triste* |
| *Salix* | *Salix reticulata* |
| | *Salix richardsonii* |

**Table S2:** Taxonomic confusion of species at for the trnL marker. The marker cannot distinguish between these species within the genus. Detection for these species is only possible at the genus level. For the matching in the harmonised taxonomic comparison these species were counted as “detected” with eDNA if the genus was detected at a given plot or site using trnL.

| genus | species |
| --- | --- |
| *Carex* | *Carex aquatilis* |
| | *Carex bigelowii* |
| | *Carex borealipolaris* |
| | *Carex capillaris* |
| | *Carex fuliginosa* |
| | *Carex membranacea* |
| | *Carex myosuroides* |
| | *Carex scirpoidea* |
| *Eriophorum* | *Eriophorum angustifolium* |
| | *Eriophorum triste* |
| *Oxytropis* | *Oxytropis arctobia* |
| | *Oxytropis maydelliana* |
| *Salix* | *Salix arctica* |
| | *Salix polaris* |
| | *Salix reticulata* |
| | *Salix richardsonii* |

**Table S3**: Detection (yes / no) of vascular plant species across methods. Species-level matching included strict species-level matches only, i.e. species that cannot be detected at the species-level with the metabarcoding are counted as absent. The harmonised taxonomic comparison (“harmonised”) accounts for the differences in taxonomic resolution for each of the two markers, species that are unable to be detected at the species-level are counted as present if the genus was detected. Genus-level matching counts each genus present, all genera encountered were fully separable with the molecular markers.

| species | botanical survey | species-level | | | harmonised | | | genus-level | | |
| --- | --- | --- | --- | --- | --- | --- | --- | --- | --- | --- |
| | | **trnl** | **ITS2** | **both** | **trnl** | **ITS2** | **both** | **trnl** | **ITS2** | **both** |
| *Arctagrostis latifolia* | X | X | X | X | X | X | X | X | X | X |
| *Arctous rubra* | X | X | X | X | X | X | X | X | X | X |
| *Astragalus alpinus* | X | X | X | X | X | X | X | X | X | X |
| *Bistorta vivipara* | X | X | X | X | X | X | X | X | X | X |
| *Cardamine digitata* | X | O | X | X | O | X | X | O | X | X |
| *Carex aquatilis* | X | O | X | X | O | X | X | X | X | X |
| *Carex atrofusca* | X | X | X | X | X | X | X | X | X | X |
| *Carex bigelowii* | X | O | X | X | O | X | X | X | X | X |
| *Carex borealipolaris* | X | O | X | X | X | X | X | X | X | X |
| *Carex capillaris* | X | O | X | X | X | X | X | X | X | X |
| *Carex fuliginosa* | X | O | X | X | X | X | X | X | X | X |
| *Carex marina* | X | X | X | X | X | X | X | X | X | X |
| *Carex membranacea* | X | O | X | X | X | X | X | X | X | X |

| species | botanical survey | species-level | | | harmonised | | | genus-level | | |
|---|---|---|---|---|---|---|---|---|---|---|
| | | **trnl** | **ITS2** | **both** | **trnl** | **ITS2** | **both** | **trnl** | **ITS2** | **both** |
| *Carex myosuroides* | X | O | X | X | X | X | X | X | X | X |
| *Carex rupestris* | X | X | X | X | X | X | X | X | X | X |
| *Carex scirpoidea* | X | O | X | X | X | X | X | X | X | X |
| *Carex simpliciuscula* | X | X | X | X | X | X | X | X | X | X |
| *Carex vaginata* | X | X | O | X | X | O | X | X | X | X |
| *Cassiope tetragona* | X | X | X | X | X | X | X | X | X | X |
| *Chamaenerion latifolium* | X | X | X | X | X | X | X | X | X | X |
| *Draba lactea* | X | X | X | X | X | X | X | X | X | X |
| *Draba nivalis* | X | X | X | X | X | X | X | X | X | X |
| *Dryas integrifolia* | X | X | X | X | X | X | X | X | X | X |
| *Dupontia fisheri* | X | X | X | X | X | X | X | X | X | X |
| *Equisetum arvense* | X | O | O | O | O | O | O | O | O | O |
| *Equisetum variegatum* | X | O | O | O | O | O | O | O | O | O |
| *Eriophorum angustifolium* | X | O | X | X | O | X | X | X | X | X |
| *Eriophorum triste* | X | O | X | X | O | X | X | X | X | X |
| *Hedysarum boreale* | X | X | X | X | X | X | X | X | X | X |
| *Hulteniella integrifolia* | X | X | X | X | X | X | X | X | X | X |
| *Juncus biglumis* | X | X | O | X | X | O | X | X | O | X |
| *Juncus triglumis* | X | X | O | X | X | O | X | X | O | X |
| *Oxyria digyna* | X | X | X | X | X | X | X | X | X | X |
| *Oxytropis arctobia* | X | O | X | X | X | X | X | X | X | X |
| *Oxytropis maydelliana* | X | O | X | X | X | X | X | X | X | X |
| *Parrya arctica* | X | X | X | X | X | X | X | X | X | X |
| *Pedicularis capitata* | X | X | X | X | X | X | X | X | X | X |
| *Pedicularis lanata* | X | X | X | X | X | X | X | X | X | X |
| *Pedicularis langsdorffii* | X | X | X | X | X | X | X | X | X | X |
| *Physaria arctica* | X | X | X | X | X | X | X | X | X | X |
| *Sabulina rubella* | X | X | X | X | X | X | X | X | X | X |
| *Salix arctica* | X | O | X | X | X | X | X | X | X | X |
| *Salix polaris* | X | O | O | O | X | O | X | X | X | X |
| *Salix reticulata* | X | O | O | O | X | X | X | X | X | X |
| *Salix richardsonii* | X | O | O | O | X | X | X | X | X | X |
| *Saxifraga aizoides* | X | X | X | X | X | X | X | X | X | X |
| *Saxifraga cespitosa* | X | O | O | O | O | O | O | X | X | X |
| *Saxifraga oppositifolia* | X | X | X | X | X | X | X | X | X | X |
| *Saxifraga tricuspidata* | X | X | X | X | X | X | X | X | X | X |
| *Silene uralensis* | X | O | X | X | O | X | X | O | X | X |
| *Tofieldia coccinea* | X | O | O | O | O | O | O | O | O | O |
| *Woodsia glabella* | X | X | O | X | X | O | X | X | O | X |
| **Total** | **52** | **30** | **41** | **45** | **42** | **43** | **48** | **47** | **46** | **49** |

**Table S4**: Vascular plant species observed at each site with the different methods of observation. eDNA observations are further broken down by marker (trnl, ITS2) or marker combination (both) and the three taxonomic levels at which the matching was carried out. Species-level matching included strict species-level matches only, i.e. species that cannot be detected at the species-level with the metabarcoding are counted as absent. The harmonised taxonomic comparison (“harmonised”) accounts for the differences in taxonomic resolution for each of the two markers, species that are unable to be detected at the species-level are counted as present if the genus was detected in a given plot. Genus-level matching counts each genus present, all genera encountered were fully separable with the molecular markers.

| site | botanical survey | species-level | | | harmonised | | | genus-level | | |
|---|---|---|---|---|---|---|---|---|---|---|
| | | **trnl** | **ITS2** | **both** | **trnl** | **ITS2** | **both** | **trnl** | **ITS2** | **both** |
| S1 | 30 | 17 | 25 | 26 | 27 | 28 | 29 | 30 | 29 | 30 |
| S2 | 31 | 17 | 23 | 25 | 26 | 25 | 28 | 27 | 26 | 28 |
| S3 | 38 | 21 | 28 | 31 | 31 | 31 | 35 | 35 | 34 | 36 |
| **Mean** | **33** | **18.3 (55%)** | **25.3 (77%)** | **27.3 (83%)** | **28 (85%)** | **28 (85%)** | **30.7 (93%)** | **30.7 (93%)** | **29.7 (90%)** | **31.3 (95%)** |

**Table S5:** Vascular plant species observed in each plot site with the different methods of observation. eDNA observations are further broken down by marker (trnl, ITS2) or marker combination (both) and the three taxonomic levels at which the matching was carried out. Species-level matching included strict species-level matches only, i.e. species that cannot be detected at the species-level with the metabarcoding are counted as absent. The harmonised taxonomic comparison (“harmonised”) accounts for the differences in taxonomic resolution for each of the two markers, species that are unable to be detected at the species-level are counted as present if the genus was detected in a given plot. Genus-level matching counts each genus present, all genera encountered were fully separable with the molecular markers.

| plot | botanical survey | species-level | | | harmonised | | | genus-level | | |
| --- | --- | --- | --- | --- | --- | --- | --- | --- | --- | --- |
| | | **trnl** | **ITS2** | **both** | **trnl** | **ITS2** | **both** | **trnl** | **ITS2** | **both** |
| S1R1 | 9 | 3 | 3 | 3 | 7 | 5 | 7 | 8 | 8 | 8 |
| S1R2 | 5 | 4 | 5 | 5 | 5 | 5 | 5 | 5 | 5 | 5 |
| S1R3 | 7 | 6 | 7 | 7 | 7 | 7 | 7 | 7 | 7 | 7 |
| S1R4 | 5 | 4 | 4 | 4 | 5 | 4 | 5 | 5 | 5 | 5 |
| S1R5 | 10 | 3 | 6 | 6 | 8 | 7 | 8 | 9 | 9 | 9 |
| S1R6 | 7 | 5 | 6 | 6 | 6 | 6 | 6 | 6 | 6 | 6 |
| S1R7 | 7 | 1 | 2 | 2 | 4 | 5 | 5 | 6 | 5 | 6 |
| S1R8 | 6 | 3 | 4 | 4 | 4 | 6 | 6 | 6 | 6 | 6 |
| S1R9 | 4 | 2 | 3 | 3 | 2 | 3 | 3 | 2 | 3 | 3 |
| S1S1 | 5 | 3 | 5 | 5 | 5 | 5 | 5 | 5 | 5 | 5 |
| S1S2 | 8 | 5 | 6 | 6 | 7 | 6 | 7 | 8 | 8 | 8 |
| S1S3 | 7 | 5 | 6 | 6 | 7 | 6 | 7 | 7 | 7 | 7 |
| S1S4 | 8 | 6 | 6 | 7 | 8 | 7 | 8 | 8 | 7 | 8 |
| S1S5 | 4 | 3 | 2 | 3 | 3 | 2 | 3 | 3 | 3 | 4 |
| S1S6 | 8 | 6 | 7 | 8 | 8 | 7 | 8 | 8 | 8 | 8 |
| S1S7 | 7 | 4 | 4 | 5 | 5 | 4 | 5 | 5 | 5 | 5 |
| S1S8 | 5 | 4 | 5 | 5 | 5 | 5 | 5 | 5 | 5 | 5 |
| S1S9 | 10 | 5 | 9 | 9 | 8 | 9 | 9 | 8 | 10 | 10 |
| S2R1 | 8 | 5 | 5 | 5 | 7 | 5 | 7 | 7 | 7 | 7 |
| S2R2 | 8 | 4 | 4 | 5 | 7 | 4 | 7 | 7 | 6 | 7 |
| S2R3 | 8 | 6 | 8 | 8 | 7 | 8 | 8 | 7 | 8 | 8 |
| S2R4 | 8 | 6 | 7 | 7 | 6 | 7 | 7 | 6 | 8 | 8 |
| S2R5 | 9 | 6 | 7 | 8 | 8 | 7 | 8 | 8 | 7 | 8 |
| S2R6 | 16 | 7 | 10 | 10 | 12 | 11 | 14 | 13 | 14 | 14 |
| S2R7 | 12 | 6 | 8 | 9 | 11 | 9 | 11 | 11 | 11 | 11 |
| S2R8 | 8 | 3 | 4 | 4 | 7 | 6 | 8 | 8 | 8 | 8 |
| S2R9 | 9 | 4 | 5 | 6 | 7 | 6 | 7 | 7 | 6 | 7 |
| S2S1 | 5 | 4 | 4 | 4 | 4 | 4 | 4 | 4 | 5 | 5 |
| S2S2 | 3 | 3 | 2 | 3 | 3 | 2 | 3 | 3 | 2 | 3 |
| S2S3 | 4 | 1 | 2 | 2 | 4 | 2 | 4 | 4 | 4 | 4 |
| S2S4 | 3 | 3 | 3 | 3 | 3 | 3 | 3 | 3 | 3 | 3 |
| S2S5 | 6 | 4 | 5 | 6 | 5 | 5 | 6 | 5 | 5 | 6 |
| S2S6 | 4 | 3 | 4 | 4 | 4 | 4 | 4 | 4 | 4 | 4 |
| S2S7 | 10 | 3 | 5 | 5 | 7 | 5 | 7 | 8 | 8 | 8 |
| S2S8 | 7 | 4 | 4 | 5 | 6 | 4 | 6 | 6 | 5 | 6 |
| S2S9 | 13 | 7 | 8 | 9 | 12 | 9 | 12 | 12 | 12 | 12 |
| S3R1 | 9 | 4 | 6 | 6 | 8 | 7 | 8 | 8 | 7 | 8 |
| S3R2 | 6 | 3 | 5 | 5 | 5 | 5 | 5 | 5 | 5 | 5 |
| S3R3 | 8 | 4 | 6 | 6 | 7 | 6 | 7 | 8 | 8 | 8 |
| S3R4 | 9 | 2 | 3 | 3 | 5 | 7 | 7 | 8 | 8 | 8 |
| S3R5 | 11 | 6 | 8 | 9 | 9 | 9 | 10 | 10 | 10 | 11 |
| S3R6 | 3 | 1 | 3 | 3 | 2 | 3 | 3 | 3 | 3 | 3 |
| S3R7 | 9 | 4 | 5 | 5 | 9 | 6 | 9 | 9 | 9 | 9 |
| S3R8 | 14 | 5 | 5 | 6 | 10 | 7 | 10 | 13 | 10 | 13 |
| S3R9 | 14 | 9 | 11 | 11 | 13 | 13 | 14 | 14 | 14 | 14 |
| S3S1 | 8 | 5 | 6 | 7 | 8 | 6 | 8 | 8 | 7 | 8 |

| plot | botanical survey | species-level | | | harmonised | | | genus-level | | |
|---|---|---|---|---|---|---|---|---|---|---|
| | | **trnl** | **ITS2** | **both** | **trnl** | **ITS2** | **both** | **trnl** | **ITS2** | **both** |
| S3S2 | 12 | 4 | 6 | 7 | 9 | 7 | 11 | 10 | 7 | 11 |
| S3S3 | 6 | 5 | 5 | 6 | 6 | 5 | 6 | 6 | 5 | 6 |
| S3S4 | 14 | 8 | 11 | 11 | 12 | 12 | 12 | 14 | 13 | 14 |
| S3S5 | 8 | 6 | 7 | 8 | 8 | 7 | 8 | 8 | 8 | 8 |
| S3S6 | 8 | 3 | 5 | 5 | 7 | 8 | 8 | 8 | 8 | 8 |
| S3S7 | 6 | 3 | 4 | 5 | 6 | 5 | 6 | 6 | 5 | 6 |
| S3S8 | 8 | 3 | 3 | 4 | 6 | 4 | 7 | 7 | 4 | 8 |
| S3S9 | 13 | 8 | 8 | 10 | 12 | 9 | 12 | 12 | 10 | 12 |
| **Mean** | **7.9** | **4.3 (54%)** | **5.4 (68%)** | **5.8 (73%)** | **6.8 (86%)** | **6 (76%)** | **7.1 (90%)** | **7.2 ( 91%)** | **7 (89%)** | **7.5 (95%)** |

**Table S6 :** Bryophyte species observed at each site with the different methods of observation. Only ITS2 was used for the bryophyte detection.

| site | botanical survey | eDNA at species-level | eDNA at genus-level |
|---|---|---|---|
| S1 | 52 | 8 | 14 |
| S2 | 31 | 4 | 6 |
| S3 | 58 | 8 | 11 |
| **Mean** | **47** | **6.7 (14%)** | **10.3 (22%)** |

**Table S7**: Detections (yes/no) of bryophyte species across the different methods (table continued on next two pages).

| species | botanical survey | eDNA at species-level | eDNA at genus-level |
|---|---|---|---|
| Abietinella abietina | X | O | O |
| Amblystegium serpens | X | O | O |
| *Anastrophyllum minutum* | X | O | O |
| *Aneura pinguis* | X | O | O |
| *Arnellia fennica* | X | O | O |
| *Blepharostoma trichophyllum* | X | O | O |
| *Brachythecium acutum* | X | O | O |
| *Brachythecium cirrosum* | X | O | O |
| *Brachythecium coruscum* | X | O | O |
| *Brachythecium turgidum* | X | O | O |
| *Bryoerythrophyllum recurvirostrum* | X | X | X |
| *Buckia vaucheri* | X | O | O |
| *Campylium bambergeri* | X | X | X |
| *Campylium stellatum* | X | O | O |
| *Catoscopium nigritum* | X | O | O |
| *Cephaloziella varians* | X | O | O |
| *Ceratodon purpureus* | X | O | O |
| *Cinclidium arcticum* | X | O | O |
| *Cyrtomnium hymenophylloides* | X | O | O |
| *Didymodon asperifolius* | X | O | X |
| *Distichium capillaceum* | X | X | X |
| *Distichium hagenii* | O | X | X |
| *Distichium inclinatum* | X | O | X |
| *Drepanocladus arcticus* | X | O | X |
| *Drepanocladus brevifolius* | X | O | X |
| *Drepanocladus turgescens* | X | O | O |
| *Encalypta alpina* | X | O | X |
| *Encalypta longicolla* | O | X | X |

| species | botanical survey | eDNA at species-level | eDNA at genus-level |
| --- | --- | --- | --- |
| *Encalypta procera* | X | X | X |
| *Encalypta rhaptocarpa* | X | X | X |
| *Encalypta vittiana* | X | O | X |
| *Eurhynchiastrum pulchellum* | X | O | O |
| *Flexitrichum flexicaule* | X | X | X |
| *Flexitrichum gracile* | X | O | O |
| *Hygroamblystegium varium* | X | O | O |
| *Hymenostylium recurvirostrum* | O | X | X |
| *Hypnum cupressiforme* | X | O | O |
| *Isopterygiopsis pulchella* | X | X | X |
| *Lewinskya speciosa* | X | O | O |
| *Meesia triquetra* | X | O | O |
| *Meesia uliginosa* | X | O | O |
| *Mnium stellare* | X | O | O |
| *Mnium thomsonii* | X | O | O |
| *Myurella julacea* | X | O | X |
| *Myurella tenerrima* | X | X | X |
| *Neoorthocaulis floerkei* | X | O | O |
| *Oncophorus wahlenbergii* | X | O | O |
| *Orthothecium chryseum* | X | X | X |
| *Orthothecium intricatum* | O | X | X |
| *Orthothecium strictum* | X | O | O |
| *Plagiochila arctica* | X | O | O |
| *Plagiomnium ellipticum* | X | O | O |
| *Platydictya jungermannioides* | X | O | O |
| *Pohlia cruda* | X | O | O |
| *Pseudoleskeella tectorum* | X | O | O |
| *Pseudostereodon procerrimus* | X | O | O |
| *Ptychostomum pallens* | X | O | O |
| *Ptychostomum pseudotriquetrum* | X | X | X |
| *Roaldia revoluta* | X | O | O |
| *Scapania gymnostomophila* | X | O | O |
| *Stegonia latifolia* | X | O | O |
| *Stereodon hamulosus* | X | O | O |
| *Syntrichia ruralis* | X | O | O |
| *Tetraplodon mnioides* | X | O | O |
| *Timmia austriaca* | X | O | O |
| *Timmia norvegica* | X | O | O |
| *Timmia sibirica* | X | O | O |
| *Timmiella anomala* | O | X | X |
| *Tomentypnum nitens* | X | O | O |
| *Tortella fragilis* | X | X | X |
| *Tortella tortuosa* | X | X | X |
| *Tritomaria scitula* | X | O | O |
| **Total** | **67** | **17** | **24** |

**Table S8:** Model parameters for the linear model predicting plot-level species richness (vascular plants and bryophytes) based on the drone-derived spectral variability (cv). The R2 for the model was 0.40.

| parameter | estimate | SE | t-statistic | p-value |
| --- | --- | --- | --- | --- |
| intercept | 4.37 | 2.29 | 1.91 | 0.062 |

| parameter | estimate | SE | t-statistic | p-value |
| --- | --- | --- | --- | --- |
| spectral variability (CV) | 25.97 | 4.34 | 5.98 | <0.001 |

**Table S9:** Model parameters for the linear model predicting plot-level species richness for vascular plants only, the predictor is the drone-derived spectral variability (cv). The R2 for the model was 0.33.

| parameter | estimate | SE | t-statistic | p-value |
| --- | --- | --- | --- | --- |
| intercept | 1.93 | 1.20 | 1.61 | 0.131 |
| spectral variability (CV) | 11.91 | 2.27 | 5.25 | <0.001 |

**Table S10:** Model parameters for the linear model predicting plot-level species richness for bryophytes only, the predictor is the drone-derived spectral variability (cv). The R2 for the model was 0.21.

| parameter | estimate | SE | t-statistic | p-value |
| --- | --- | --- | --- | --- |
| intercept | 2.45 | 1.93 | 1.27 | 0.21 |
| spectral variability (CV) | 14.07 | 3.65 | 3.85 | <0.001 |

**Table S11:** Coordinates for the centre of the study site locations. Coordinates are provided in Easting / Northing UTM 13N (EPSG:32613).

| location | centroid | SW-corner | NW-corner | NE-corner | SE-corner |
| --- | --- | --- | --- | --- | --- |
| Site 1 | 501343.8 7668643.0 | 501195.5 7668493.0 | 501193.1 7668793.0 | 501493.2 7668793.0 | 501493.8 7668494.0 |
| Site 2 | 510314.4 7673890.0 | 510165.8 7673741.0 | 510164.5 7674039.0 | 510462.0 7674041.0 | 510464.6 7673741.0 |
| Site 3 | 482943.6 7667928.0 | 482787.5 7667778.0 | 482787.5 7668078.0 | 483099.7 7668078.0 | 483099.7 7667778.0 |

**Table S12:** Ground sampling distance (GSD) and geolocation accuracy for the multispectral reflectance maps based on the drone imagery. We used four ground control points (GCPs) for constraining the model and withheld one GCPs as a “check point” for independent accuracy assessment.

| Site | GSD (cm) | Root mean square error GCPs (cm) | Mean reprojection error GCPs [pixel(s)] | Reprojection error check point [pixel(s)] |
| --- | --- | --- | --- | --- |
| Site 1 | 8.15 | 5 | 0.33 | 0.35 |
| Site 2 | 8.07 | 3 | 0.20 | 0.43 |
| Site 3 | 9 | 11 | 0.24 | 0.22 |

**Table S13:** Taxonomic confusion of bryophyte species encountered at the ITS2 marker. The marker cannot distinguish between these species within the genus. Detection for these species is only possible at the genus level. For the matching in the harmonised taxonomic comparison these species were counted as “detected” with eDNA if the genus was detected at a given plot or site using the marker. An additional 8 other species were confused with species in DS-BITSR that were not observed in our botanical surveys, hence receiving a genus-level assignment.

| genus | species |
| --- | --- |
| *Brachythecium* | *coruscum* |
| | *turgidum* |
| *Campylium* | *bambergeri* |
| | *stellatum* |

### Figures

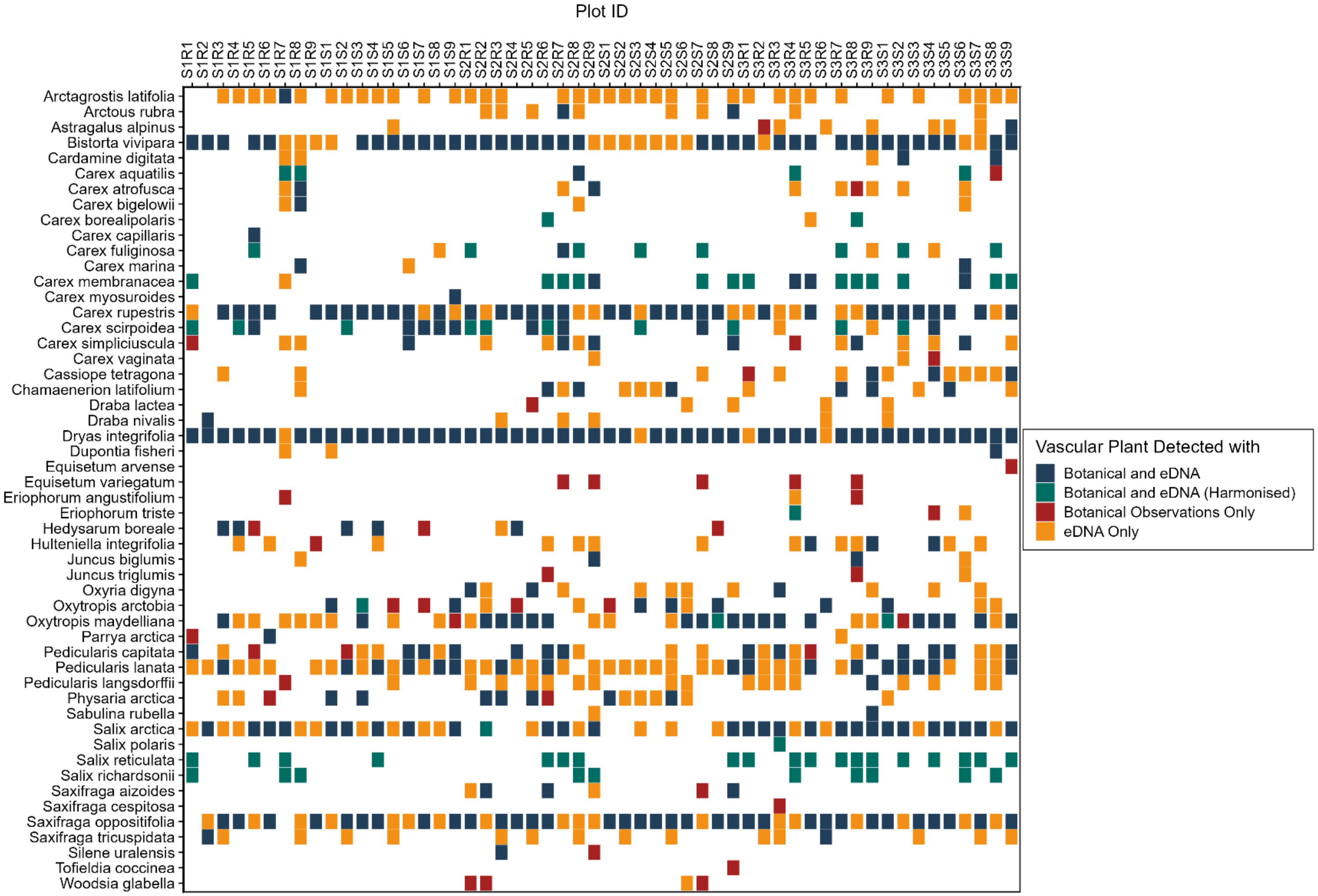



**Figure S1:** Plot-level plant species detection for each method. “Botanical and eDNA” represents the strict species-level comparison between botanical observations and eDNA detections. “Botanical and eDNA (harmonised)” represents the additional species that are included in the harmonised taxonomic comparison. The harmonised taxonomic comparison accounts for the differences in taxonomic resolution for each of the two markers, species that are unable to be detected at the species-level by a given marker are counted as present if the genus was detected in a given plot.

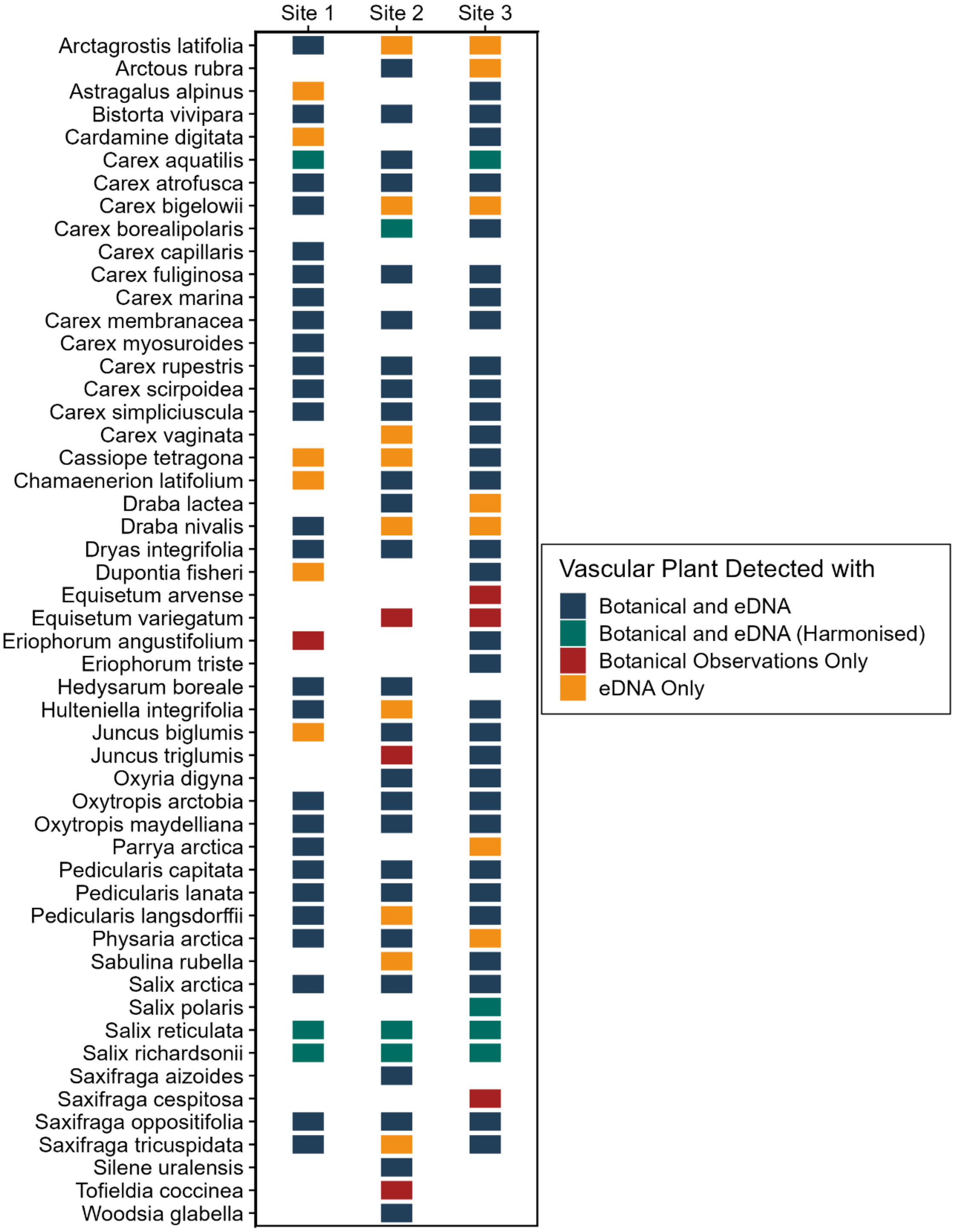


**Figure S2:** Site-level plant species detection for each method. “Botanical and eDNA” represents the strict species-level comparison between botanical observations and eDNA detections. “Botanical and eDNA (harmonised)” represents the additional species that are included in the harmonised taxonomic comparison. The harmonised taxonomic comparison accounts for the differences in taxonomic resolution for each of the two markers, species that are unable to be detected at the species-level by a given marker are counted as present if the genus was detected in a given plot.

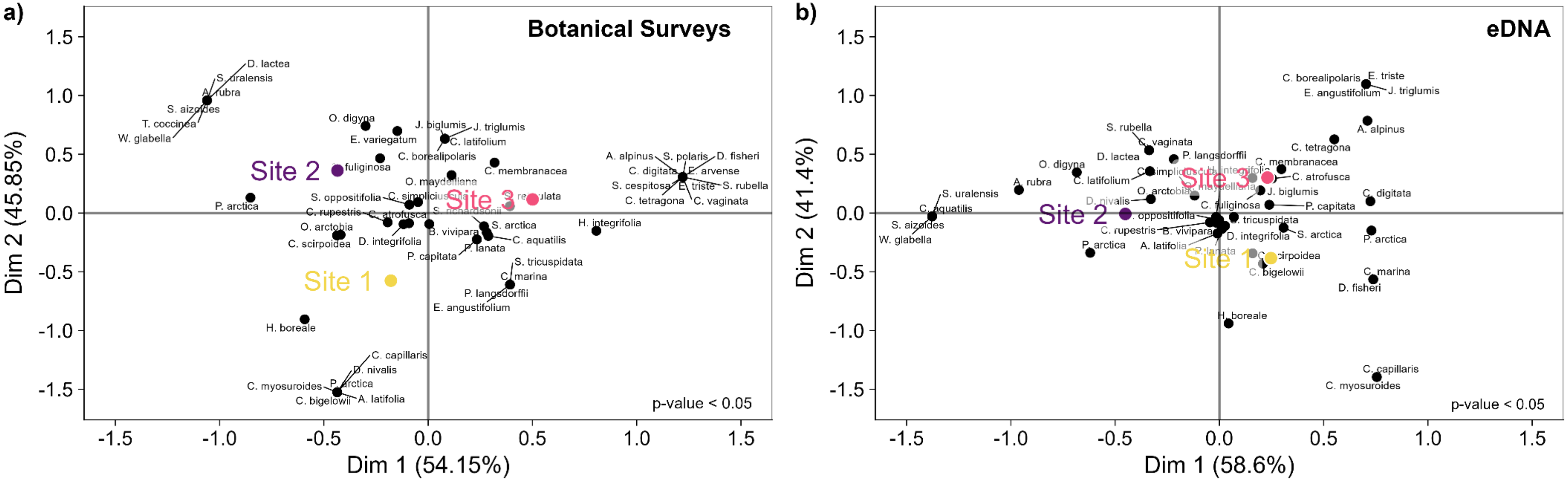


**Figure S3:** Correspondence analyses between species communities (numbers of plots observed) at the three sites based on the different methods of observations. a) Species level observations of vascular plant for each given site. b) Species-level observations of vascular plants using eDNA. Note that only the strict-species level observations were included here.

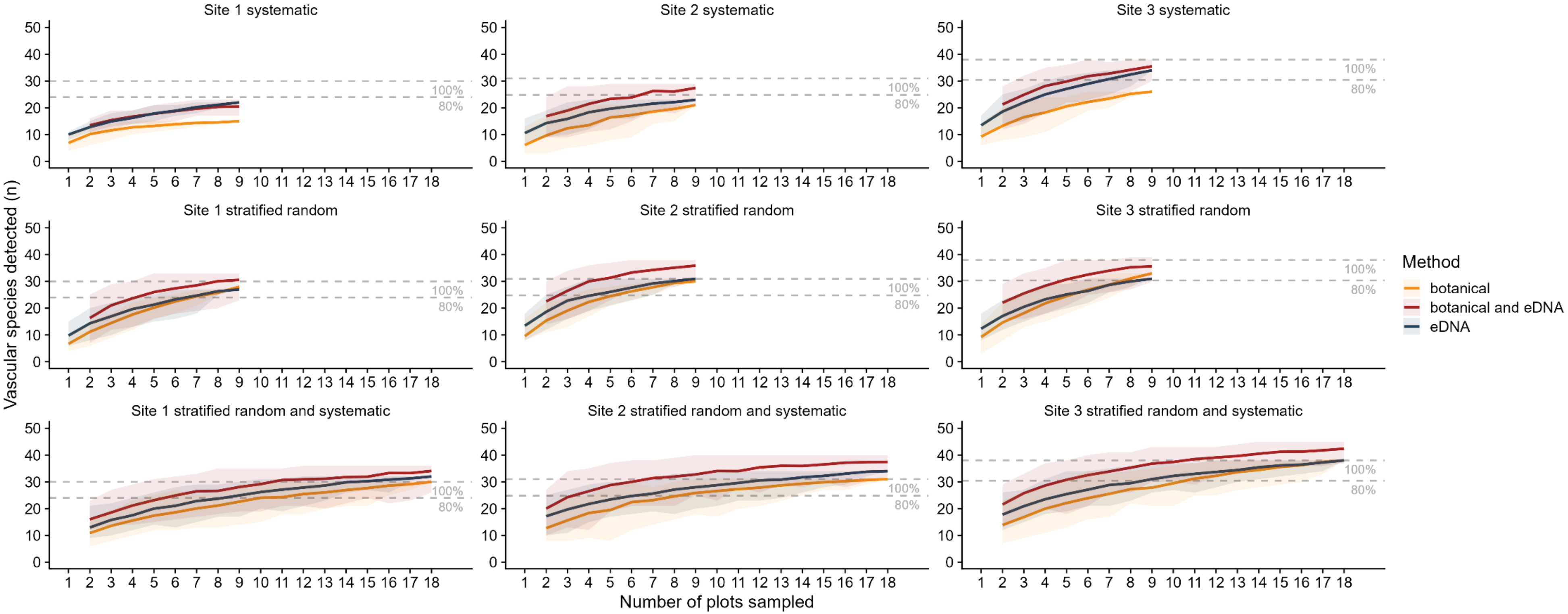


**Figure S4:** Rarefaction curves for the vascular plant species richness, split by the two sampling strategies (regular grid: “systematic” and stratified random) and the three combinations of observational methods (botanical, eDNA and both). Dashed grey lines indicate 80% and 100% of the species richness as observed with the botanical observations including all 18 plots at a given site. Note that the combined species richness may exceed 100% as additional species were detected using eDNA that were not detected in the botanical observations.

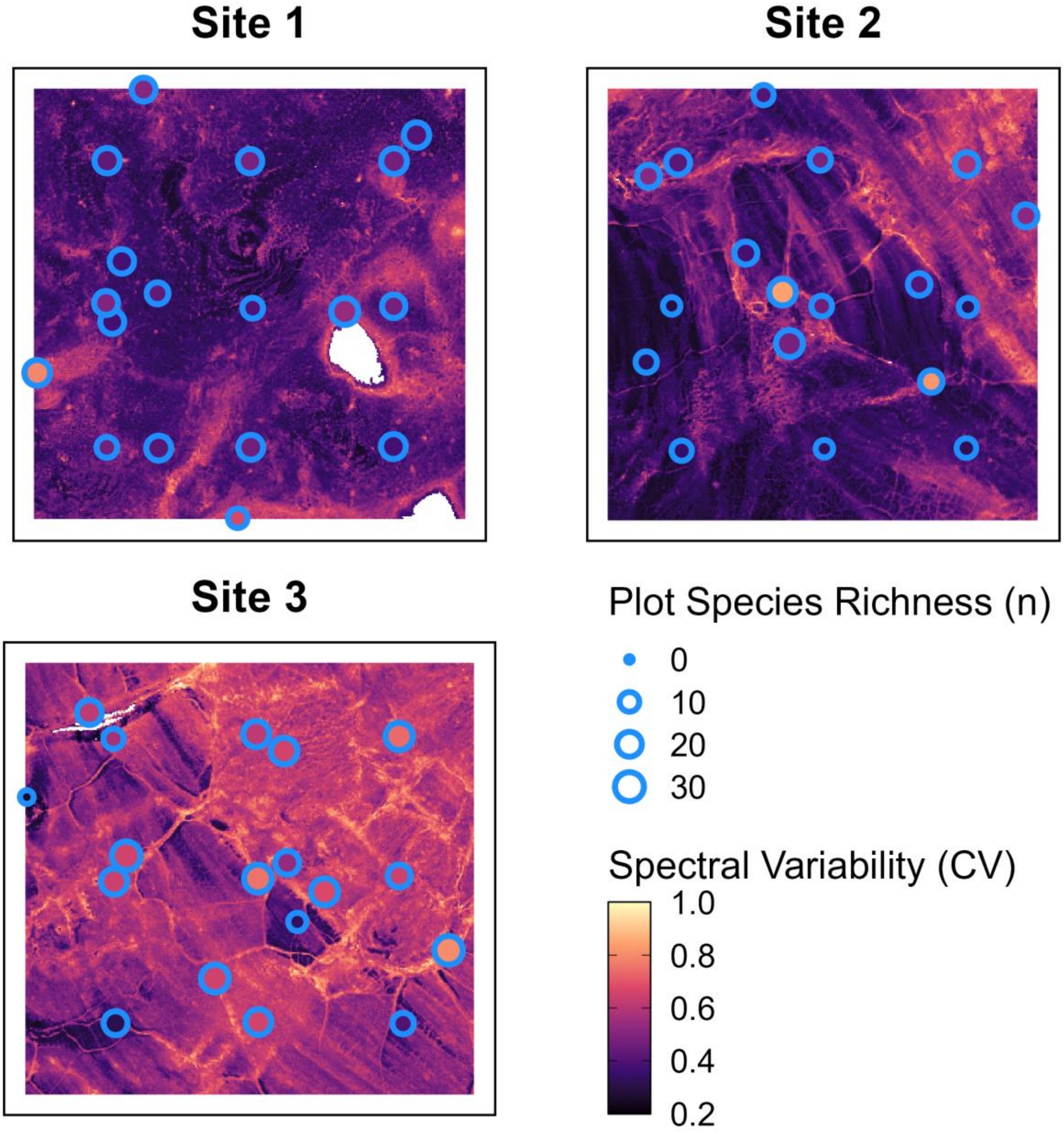



**Figure S5:** Spectral variability (CV) derived from the multispectral drone imagery. Plot locations and their species richness (botanical observations) are indicated by the blue circles and their size. The fill colour of the circles represents the spectral variability derived from the drone data for the plot area. Background maps show the spectral variability of the drone image (original resolution: 8-9 cm) for 1 m x 1 m windows.

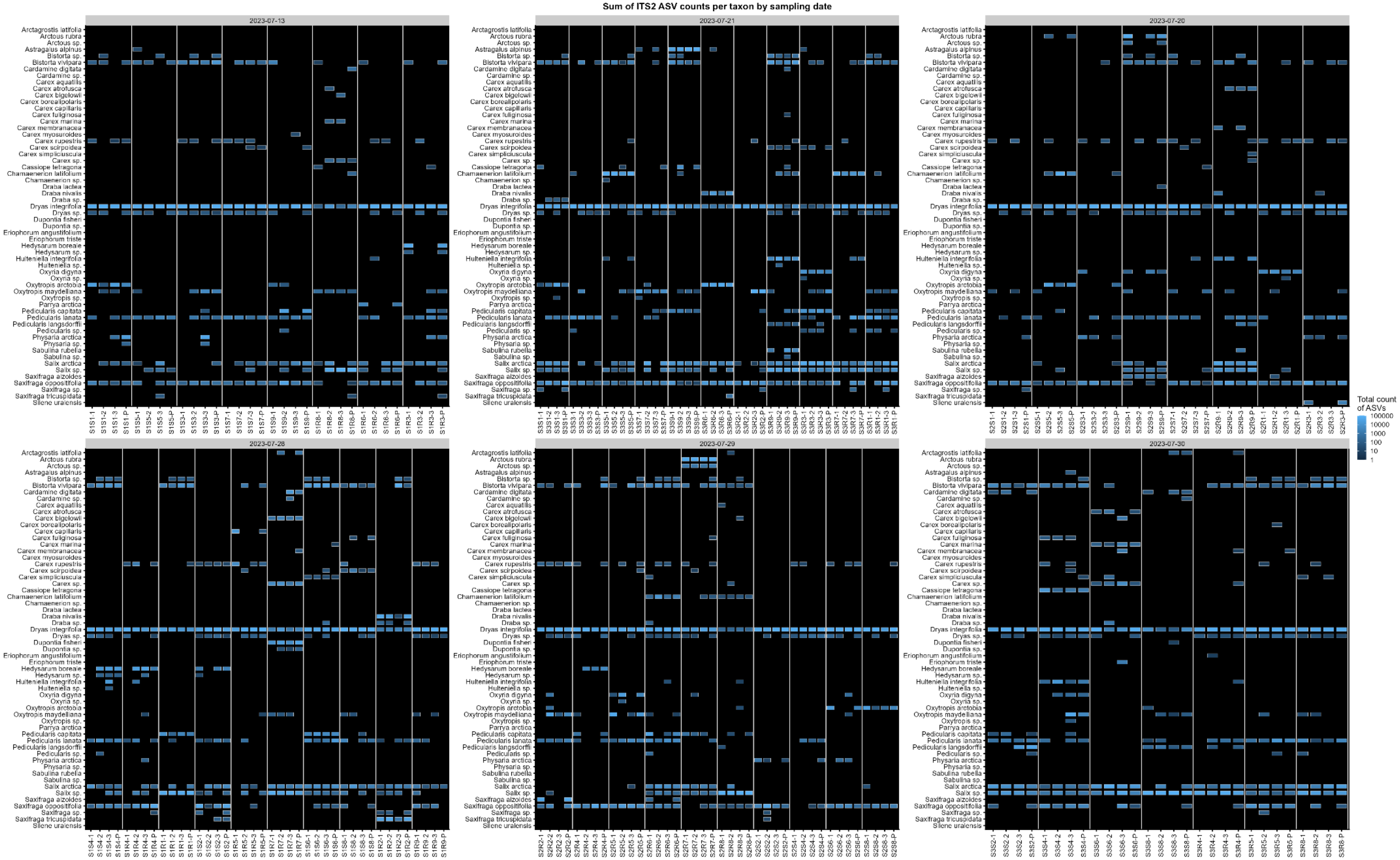


**Figure S6:** Summed count for all ASVs assigned to a vascular plant taxon for the ITS2 marker, grouped by the collection date of the soil. Note the logarithmic colour ramp.

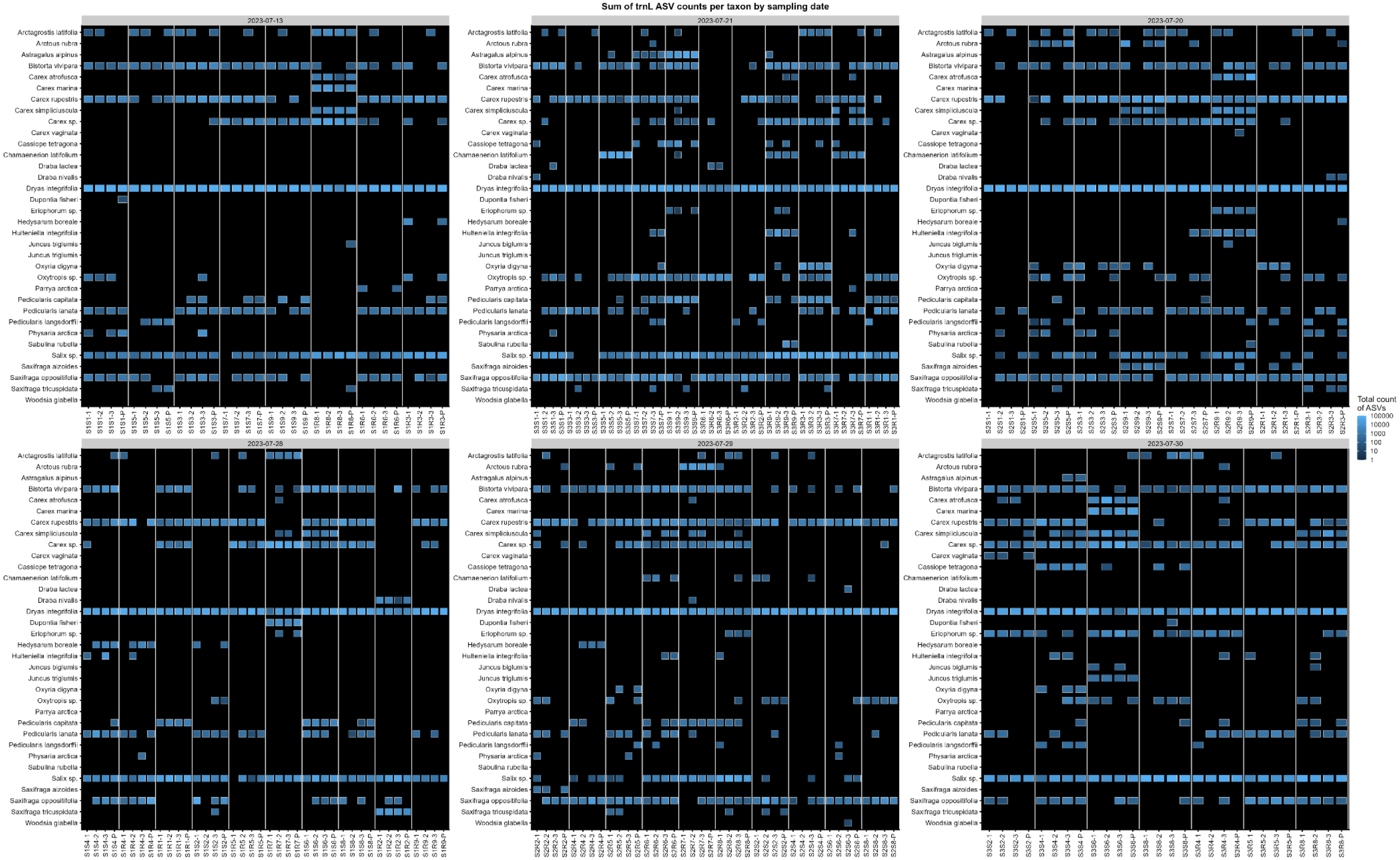


**Figure S7:** Summed count for all ASVs assigned to a vascular plant taxon for the trnL marker, grouped by the collection date of the soil. Note the logarithmic colour ramp.

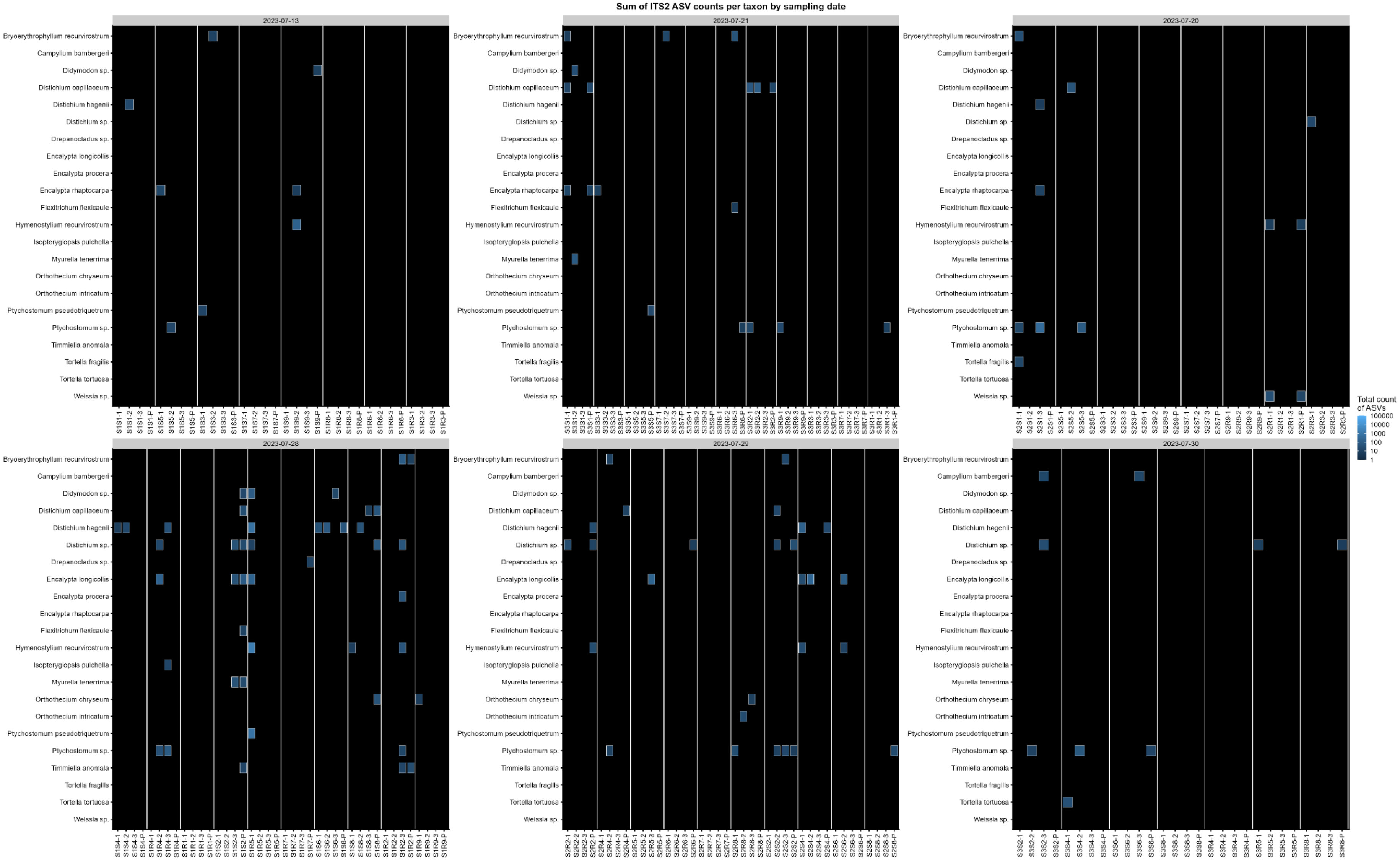


**Figure S8:** Summed count for all ASVs assigned to a bryophyte taxon for the ITS2 marker, grouped by the collection date of the soil. Note the logarithmic colour ramp.
